# Calibrating a brain foundation model to individual viewers

**DOI:** 10.64898/2026.12.10.772790

**Authors:** Raphael Hauser, Emre Kavak, Young-Eun Lee, Manish Saggar

## Abstract

Brain foundation models predict stimulus-evoked neural responses across individuals, but their capacity for personalization remains poorly understood. Here, we investigated how individual calibration data improve predictions of cortical responses to naturalistic movies using the pretrained multimodal model TRIBE v2. Across two cohorts (HCP, N = 174; Spacetop, N = 79), a population readout fitted to the frozen representation improved upon zero-shot predictions. Adding a participant-specific ridge correction (ridge personalization) improved accuracy in a prespecified HCP confirmation (30 of 30, mean 0.0079), across a full-cohort HCP extension (169 of 174; family-weighted mean 0.0064, 95% CI 0.0054 to 0.0075), and in a prespecified Spacetop replication (77 of 79, mean 0.0061). Calibration benefits were participant-specific, increased with personal data, and were distributed across the cortex. Neither joint fine-tuning, linear probing followed by fine-tuning, nor low-rank adaptation improved over ridge personalization. However, the empirical mean response of other viewers to the same movies substantially outperformed personalized predictions, with an accuracy advantage roughly an order of magnitude larger than individual calibration gains. Together, these findings demonstrate the utility of frozen brain foundation models for individualized neural prediction while highlighting the substantial shared stimulus-locked neural response structure that remains unexplained by TRIBE v2.

## Introduction

People watching the same movie exhibit strongly synchronized neural responses, reflecting shared processing of sensory, cognitive, and affective information. Yet individuals also differ systematically in their responses to the same stimulus [1, 2]. Capturing both shared and individual-specific neural responses is central to understanding how common functional organization gives rise to individual variability in brain function. Encoding models provide a computational framework for predicting these responses from stimulus features. Traditionally, such models are fitted separately for each voxel or vertex of each participant using regularized linear regression on a fixed feature space [3, 4]. For naturalistic stimuli, these features are increasingly derived from pretrained deep neural networks [5]. However, fitting individual encoding models requires substantial amounts of participant-specific neuroimaging data, motivating approaches that leverage neural response structure shared across individuals.

Brain foundation models offer a promising alternative by learning representations that generalize across stimuli and individuals. TRIBE v2, for example, learns a mapping from pretrained video, audio, and language features to fMRI responses through a transformer-based encoder and participant-specific readouts, trained on four naturalistic neuroimaging datasets comprising 25 participants [6, 7]. The pretrained model can predict cortical responses to previously unseen movies without requiring neuroimaging data from the target individual. However, this zero-shot prediction is identical for all new viewers and therefore cannot capture systematic individual differences in their responses. This raises an important question: to what extent can a population-trained representation support individualized neural prediction without modifying the underlying foundation model?

Several approaches have been proposed to leverage shared neural response structure when constructing individualized encoding models. Hyperalignment accounts for individual differences in functional topography by aligning neural responses within a common representational space [8–10]. Other approaches combine encoding models from different participants [11], align new participants to reference participants’ models [12], or learn participant-specific components of a shared encoder [5, 13, 14]. More recently, RABBiT demonstrated that a pretrained speech-driven brain foundation model can be adapted using limited personal data by updating participant-specific deviation parameters while keeping the remaining model fixed [15]. In its original evaluation, TRIBE v2 was personalized through fine-tuning on individual recordings from the Human Connectome Project (HCP) 7T movie dataset [7]. However, this procedure was compared with individual encoding models fitted from scratch, rather than with personalized readouts of the same frozen representation. Consequently, it remains unclear how much individual calibration data improve predictions beyond a population-adapted model, whether these improvements are specific to the individual, and whether updating the pretrained encoder provides additional benefits.

Here, we investigated the capacity of TRIBE v2 to support individualized predictions of cortical responses to naturalistic movies. We first fitted a shared ridge readout of the frozen representation using other participants’ mean neural responses, and then introduced a participant-specific ridge correction (ridge personalization) using individual calibration recordings. We evaluated this approach across 174 HCP participants from 89 family units, including a prespecified confirmation in 30 participants, and a prespecified replication in 79 participants from an independent neuroimaging cohort, Spacetop [16]. We examined whether calibration gains were specific to the individual, how they depended on the amount of personal data, and how they were distributed across the cortex. We further compared ridge personalization with spatial personalization, conventional encoding models, and three encoder-updating strategies: joint fine-tuning, ridge personalization + LP-FT (linear probing followed by fine-tuning), and ridge personalization + LoRA (low-rank adaptation). Finally, we used the empirical mean neural response of other viewers to the same test movies as a reference for contextualizing the magnitude of individual calibration gains. Our results demonstrate that frozen brain foundation model representations support individualized neural prediction, while revealing substantial shared stimulus-locked neural response structure that remains unexplained by the model.

## Results

### Calibrating the model to one viewer

We used the four 7T movie runs of the HCP Young Adult study [17]. Each run joins several film clips, and the four runs contain different clips. Two runs, MOVIE1 and MOVIE2, served for calibration and the other two, MOVIE3 and MOVIE4, for testing. Responses were resampled to the fsaverage5 cortical surface that TRIBE v2 predicts and restricted to the movie segments, giving 1,418 calibration seconds and 1,395 test seconds per participant at 18,954 cortical vertices (Methods). Accuracy was the Pearson correlation over time between the predicted and measured held-out response at each vertex, averaged over vertices and over the two test runs.

Five methods were evaluated for predicting an individual participant’s neural responses (Fig. 1, Table 1). (1) **Zero-shot prediction** uses the released model’s average-viewer readout and requires no calibration data. (2) **Shared readout** is a ridge regression from the frozen encoder’s 2,048-dimensional representation to the mean calibration response of other participants. Because the HCP cohort includes twins and other siblings, participants were split into five folds that keep each family together. A participant’s shared readout used only the participants outside that participant’s fold, here called the population, so no relative contributed. (3) **Ridge personalization** adds a second ridge regression on the same features, fitted to the participant’s measured calibration response minus the shared prediction. Because both regressions use the same standardized features, this procedure is equivalent to fitting a participant-specific ridge regression regularized toward the shared readout rather than toward zero. Both steps keep the pretrained encoder frozen. (4) **Spatial personalization** also keeps the encoder frozen and instead maps the shared prediction into the participant’s cortex: each vertex receives a weighted combination of the shared prediction at nearby vertices, from orthogonal transforms in 20-mm patches estimated from the participant’s calibration response and the group mean response (searchlight hyperalignment [9]). (5) **Joint fine-tuning**, a reconstruction of TRIBE v2’s own fine-tuning [7], updates the encoder and readouts on the same calibration recordings; it is described in full with its results.

**Fig. 1:**
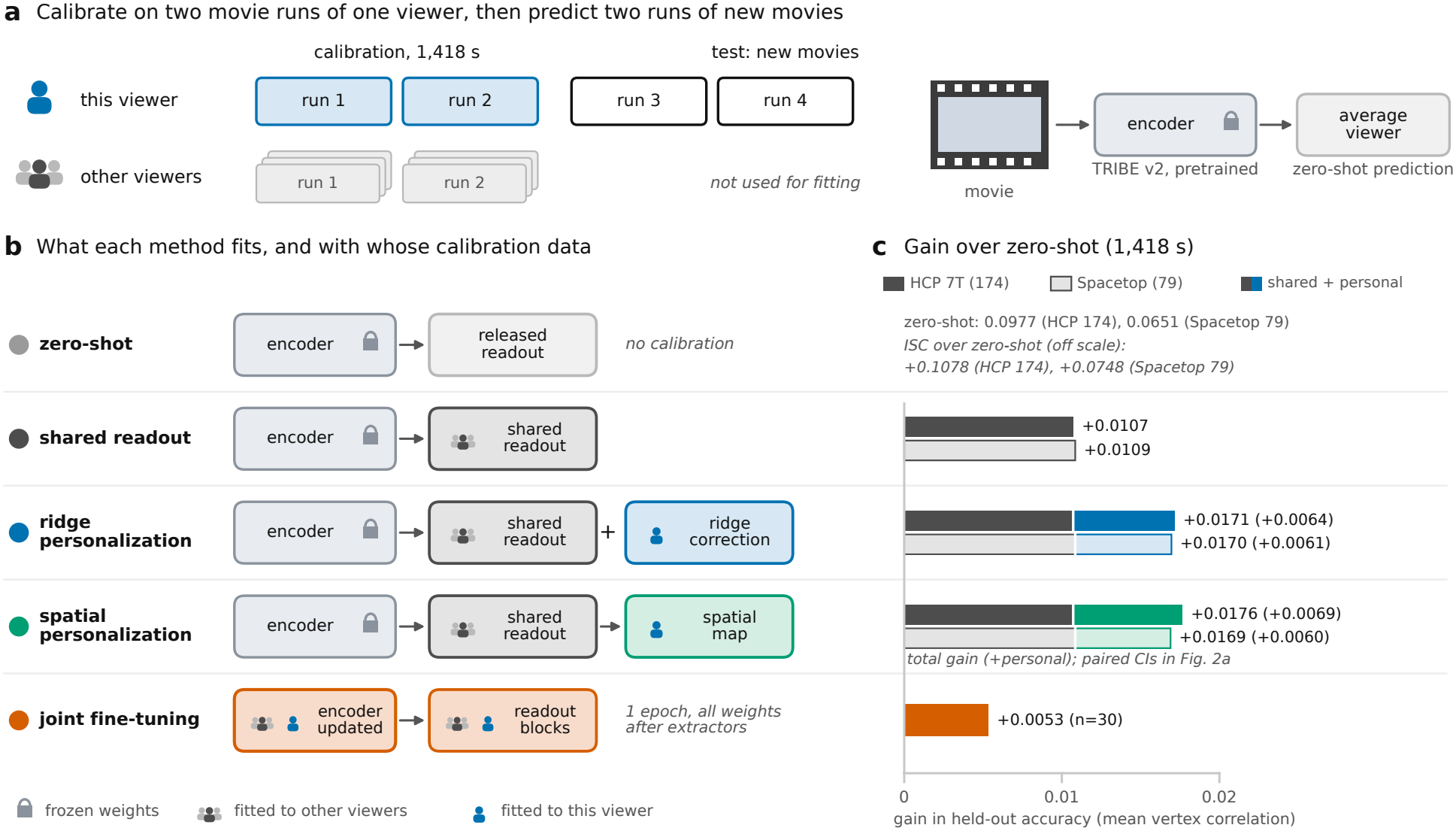
Adapting a frozen encoder to one viewer. (a) Each participant was calibrated on two HCP 7T movie runs and tested on two runs containing different movies. Methods could also use the same two runs from participants outside the participant’s fold; no test run of any participant was used for fitting. The released TRIBE v2 model predicts an average viewer without calibration (zero-shot). (b) The five full-data methods compared with 1,418 s of calibration: components kept frozen (lock) or fitted (colored), and whose calibration recordings fit each component. Both ridge personalization (shared readout plus personal ridge correction) and spatial personalization (shared readout plus searchlight spatial map) keep the encoder frozen; joint fine-tuning updates every encoder weight after the frozen feature extractors and the readout blocks for one epoch. (c) Full-cohort gain in held-out accuracy over the zero-shot prediction at 1,418 s, averaged across the 89 HCP families (174 participants, family-equal mean; solid bars) and 79 Spacetop participants (light bars; joint fine-tuning shown for the 30 HCP confirmation participants). For the two personalization methods, gray bar segments show the shared-readout gain over zero-shot and colored segments show the additional personal calibration increment, with total gain and (+personal) printed to the right. The intersubject correlation (ISC) of other viewers’ measured responses to the test movies is shown as an empirical reference off this scale. Paired contrasts with 95% confidence intervals appear in Fig. 2.

**Table 1:** Methods compared. The population is every participant outside the participant’s family fold (139 to 141 people in HCP and 63 or 64 in Spacetop). Calibration recordings are MOVIE1 and MOVIE2 in HCP (sessions 1 and 2 in Spacetop). The input-feature baseline fits the two ridge steps to the input features of TRIBE v2. The last four methods comprise the individual FIR model and three encoder-updating procedures: joint fine-tuning, ridge personalization + LP-FT and ridge personalization + LoRA.

| Method | What is fitted | Calibration data | Hyperparameters |
|---|---|---|---|
| Zero-shot | nothing; the released average-viewer readout | none | none |
| Shared readout | ridge regression from the frozen representation to the population’s mean response | population | penalty chosen on two validation clips of the mean response |
| Ridge personalization | shared readout plus a second ridge regression from the same features to the participant’s residual from the shared prediction | population and participant | penalty chosen by leaving one calibration run out, then refitted on both |
| Spatial personalization | searchlight orthogonal Procrustes transform from the participant’s response to the mean response, applied to the shared prediction | population and participant | searchlight radius fixed at 20 mm |
| Joint fine-tuning | every encoder weight after the frozen feature extractors, and one readout block of 128 × 20,484 weights per participant, for one epoch | population and participant | released configuration, not tuned |
| Individual FIR model | ridge regression from the input features at five delays (3 to 7 s) to the participant’s response | participant | penalty per vertex chosen by leaving one calibration run out, then refitted on both |
| Ridge personalization + LP-FT | every encoder weight after the frozen feature extractors, and a personal readout initialized at ridge personalization | population (initial readout) and participant | learning rate and number of steps, including none, chosen by validation within the calibration runs |
| Ridge personalization + LoRA | rank-8 low-rank adapters on the eight attention layers and the personal readout initialized from ridge personalization | population (initial readout) and participant | recipe selected in HCP; number of optimization steps, including none, selected by calibration-session validation in Spacetop |

Follow-up analyses refitted ridge personalization and spatial personalization with less of each participant’s calibration data and added an individual encoding model with finite-impulse-response (FIR) delays, fitted to the participant alone, alongside two encoder-updating variants initialized from ridge personalization: **ridge personalization + LP-FT** (linear probing followed by fine-tuning [18]) and **ridge personalization + LoRA** (low-rank adaptation [19]).

Ridge personalization was initially evaluated in a prespecified confirmation in 30 participants, one from each of 30 family units, whose individual outcomes under personal calibration had not been examined in earlier analyses (Methods). We subsequently extended both ridge personalization (at all four calibration budgets) and spatial personalization (at 1,418 s) to all 174 HCP participants across 89 family units, including the original confirmation sample, and to all 79 Spacetop participants (the latter originally prespecified for ridge personalization at 1,418 s). The 30-participant HCP sample also hosted the prespecified spatial confirmation, joint fine-tuning, LP-FT and calibration-amount FIR comparisons, with protocols and primary contrasts fixed before their predictions were scored. Differences are paired within participant and are reported with 95% bootstrap confidence intervals and two-sided sign-flip tests, accounting for family structure where applicable (Methods). We considered a difference resolved when its confidence interval excluded zero; for the five follow-up contrasts corrected together using the Holm method, the adjusted *p* value was additionally required to be below 0.05.

### Population pooling and individual calibration improve prediction across two cohorts

The shared readout raised mean accuracy from 0.0981 for the zero-shot prediction to 0.1059, a paired gain of 0.0078 (95% CI 0.0051 to 0.0105; sign-flip *p* = 0.0001) that was positive in 26 of 30 participants; this summary was computed after the confirmation and is descriptive. The personal ridge correction added 0.0079 (0.0055 to 0.0103; *p* = 0.0001), 7.5% of the shared readout’s accuracy, which met the confirmation’s decision rule of an interval above zero with *p <* 0.05. The gain was positive in all 30 participants, with quartiles of 0.0014, 0.0096 and 0.0147, and in both test runs, 0.0064 in MOVIE3 and 0.0094 in MOVIE4 (Supplementary Table 1).

To determine whether the calibration gain was participant-specific, rather than simply reflecting a refinement of the shared prediction, we applied corrections fitted to other participants within the same fold. These corrections reduced accuracy relative to the shared readout by 0.0010 (95% CI 0.0007 to 0.0013), with improvements in only 3 of 30 participants. The participant’s own correction outperformed other participants’ corrections by 0.0089 (0.0065 to 0.0114), demonstrating the participant specificity of the calibration benefit.

We extended ridge personalization to all 174 HCP participants, including the 30 confirmation participants. Weighting each of the 89 family units equally, mean accuracy was 0.0977 for the zero-shot prediction, 0.1084 for the shared readout and 0.1148 with ridge personalization. The personal ridge correction added 0.0064 (95% CI 0.0054 to 0.0075, *p* = 0.0001), with gains in 169 of 174 participants and 88 of 89 family units (Fig. 2a). A participant’s own correction exceeded a same-fold nonrelative’s correction by 0.0085 (0.0073 to 0.0097). The gain was positive in both test runs and changed little when participants were weighted equally instead of families (Supplementary Note 2, Supplementary Tables 3 and 4).

**Fig. 2:**
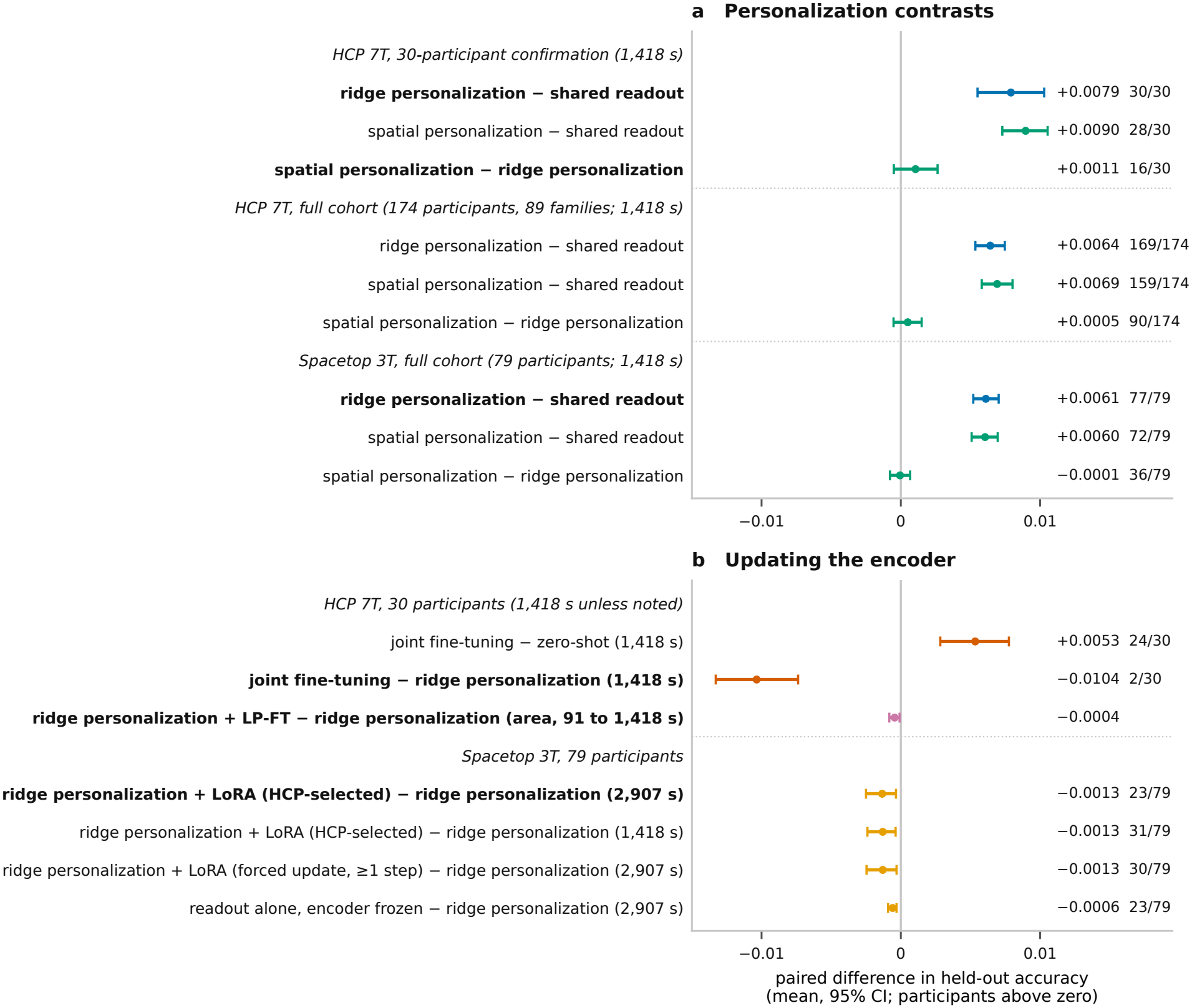
Personalization contrasts and tested encoder updates. Paired differences in held-out accuracy with 95% bootstrap intervals and participant counts above zero. Bold labels mark prespecified primary contrasts; remaining rows are secondary or follow-up extensions. (a) Personalization contrasts at 1,418 s in the 30 HCP confirmation participants, the full HCP cohort (174 participants across 89 families including the 30 confirmation participants, family-equal mean) and the 79 Spacetop participants (confound-regressed targets, five test runs). Shared readout versus zero-shot gains appear in Fig. 1c; per-run HCP values and full-cohort subsets appear in Supplementary Tables 1, 3, 4 and 8. (b) Encoder-updating procedures in HCP (30 participants) and Spacetop (79 participants), each compared against ridge personalization (and zero-shot for joint fine-tuning), labeled by calibration amount. The ridge personalization + LP-FT contrast is the normalized area over 91 to 1,418 s (reversed in sign relative to the text; unadjusted interval, Holm *p* = 0.052; Supplementary Table 5), with no positive count because validation kept step 0 (an exact tie) in 45 of 120 participant-amount pairs. In Spacetop, exact ties at step 0 are not counted as above zero.

The confirmation was repeated in 79 participants of the Spacetop study [16], scanned at 3T at another site while watching other films, and preprocessed with a different pipeline (Methods). The protocol, the primary contrast and a decision rule with four outcomes were fixed before any Spacetop cortical target was built. Each participant was calibrated on two scanning sessions and tested on the five runs of two later sessions, held on other days and containing 19 clips that did not appear in calibration. The correction was fitted to 1,418 seconds of calibration data, the HCP amount, and the shared readout to the mean response of the 63 or 64 participants outside the participant’s fold.

The correction improved on the shared readout by 0.0061 (95% CI 0.0052 to 0.0070; *p* = 0.0001), and the gain was positive in 77 of 79 participants. This was 8.0% of the shared readout’s accuracy, against 7.5% in the HCP confirmation and 5.9% in the full HCP cohort, and the prespecified rule gave the outcome “replicated”. Accuracies were lower than in HCP throughout: 0.0651 for the zero-shot prediction, 0.0760 for the shared readout and 0.0821 with the correction (Fig. 1c). As in HCP, the gain came from the participant’s own correction, which exceeded another participant’s by 0.0086 (0.0076 to 0.0096), in all 79. The rule gave the same outcome without regressing out head motion and other nuisance signals, the gain was above zero in each test session, and it rose to 0.0112 (0.0100 to 0.0123) with all 2,907 seconds of calibration data (Supplementary Table 2).

The shared readout improved on the zero-shot prediction by 0.0109 (0.0093 to 0.0123; 75 of 79 participants). At 1,418 seconds of calibration, the personal correction accounted for 36% of the total improvement over zero-shot prediction in Spacetop, comparable to 37.4% in the full HCP cohort. With all 2,907 seconds of calibration data, the personal correction contributed approximately as much as the shared readout. Together, these findings demonstrate that population pooling and individual calibration provide complementary benefits, with remarkably consistent participant-specific gains across the two independent cohorts.

### Spatial personalization also improves prediction

As an alternative to ridge personalization, we tested whether aligning the shared prediction to an individual’s functional topography could improve prediction accuracy (spatial personalization). In the 30-participant HCP confirmation, spatial personalization increased accuracy over the shared readout by 0.0090 (95% CI 0.0073 to 0.0105; 28 of 30 participants), reaching a mean accuracy of 0.1148 (Fig. 2a). The difference between spatial personalization and ridge personalization was not statistically significant (0.0011, 95% CI −0.0005 to 0.0026; *p* = 0.20), with 16 of 30 participants favoring spatial personalization and mean differences of 0.0002 and 0.0019 in MOVIE3 and MOVIE4, respectively.

Applying another participant’s spatial map to the same shared prediction reduced accuracy below the shared readout by 0.0151 (95% CI 0.0135 to 0.0167) in all 30 participants, supporting the participant specificity of the spatial personalization benefit. Spatial personalization also reduced the spatial smoothness of predicted responses: the mean correlation between neighboring cortical vertices decreased from 0.942 for the shared readout to 0.789 following alignment.

Extending spatial personalization at 1,418 labeled seconds to both full cohorts confirmed this pattern (Fig. 2a, Supplementary Table 8). Across all 174 HCP participants (89 families, family-equal mean), spatial personalization reached 0.1153 (95% CI 0.1102 to 0.1203), gaining 0.0069 (0.0058 to 0.0080; *p* = 0.0001; 159 of 174 participants, 82 of 89 families) over the shared readout. Against ridge personalization (0.1148), the paired difference was 0.0005 (95% CI −0.0005 to 0.0015; *p* = 0.332; 90 of 174 participants), splitting across test runs (−0.0004 in MOVIE3 and 0.0014, 95% CI 0.0002 to 0.0026, in MOVIE4). In Spacetop (*n* = 79), spatial personalization reached 0.0820 (0.0775 to 0.0863), gaining 0.0060 (0.0051 to 0.0070; *p* = 0.0001; 72 of 79 participants) over the shared readout and differing from ridge personalization by −0.0001 (95% CI −0.0008 to 0.0007; *p* = 0.875; 36 of 79). In both full cohorts, applying another participant’s spatial map reduced accuracy below the shared readout in every participant (by 0.0168 in HCP and 0.0136 in Spacetop), giving own-minus-other advantages of 0.0238 (0.0221 to 0.0254; 170 of 174 HCP participants) and 0.0196 (0.0181 to 0.0211; all 79 Spacetop participants). Spatial personalization again lowered adjacent-vertex similarity from 0.9425 to 0.7871 in HCP and from 0.9426 to 0.7563 in Spacetop.

### Individual calibration benefits increase with the amount of personal data

To examine how personalization benefits depend on the amount of individual calibration data, we refitted ridge personalization and spatial personalization using 91, 356, 710 or 1,418 labeled seconds from each participant’s calibration recordings, first in the 30-participant HCP sample alongside ridge personalization + LP-FT and an individual FIR encoding model (Supplementary Fig. 2) and then for ridge personalization across both full cohorts (Fig. 3a,b). These amounts corresponded to the first sixteenth, quarter, half or all of the retained time points of each calibration clip in HCP, and to nested prefixes of each calibration session in Spacetop, with all runs acquired and preprocessed in full (Methods). The shared readout remained fixed across all calibration amounts, so only the amount of participant-specific data varied. Comparisons across calibration amounts in the 30-participant protocol were summarized using the normalized area under the difference curve on a logarithmic axis, with the five primary contrasts corrected for multiple comparisons using the Holm method (Supplementary Table 5).

**Fig. 3:**
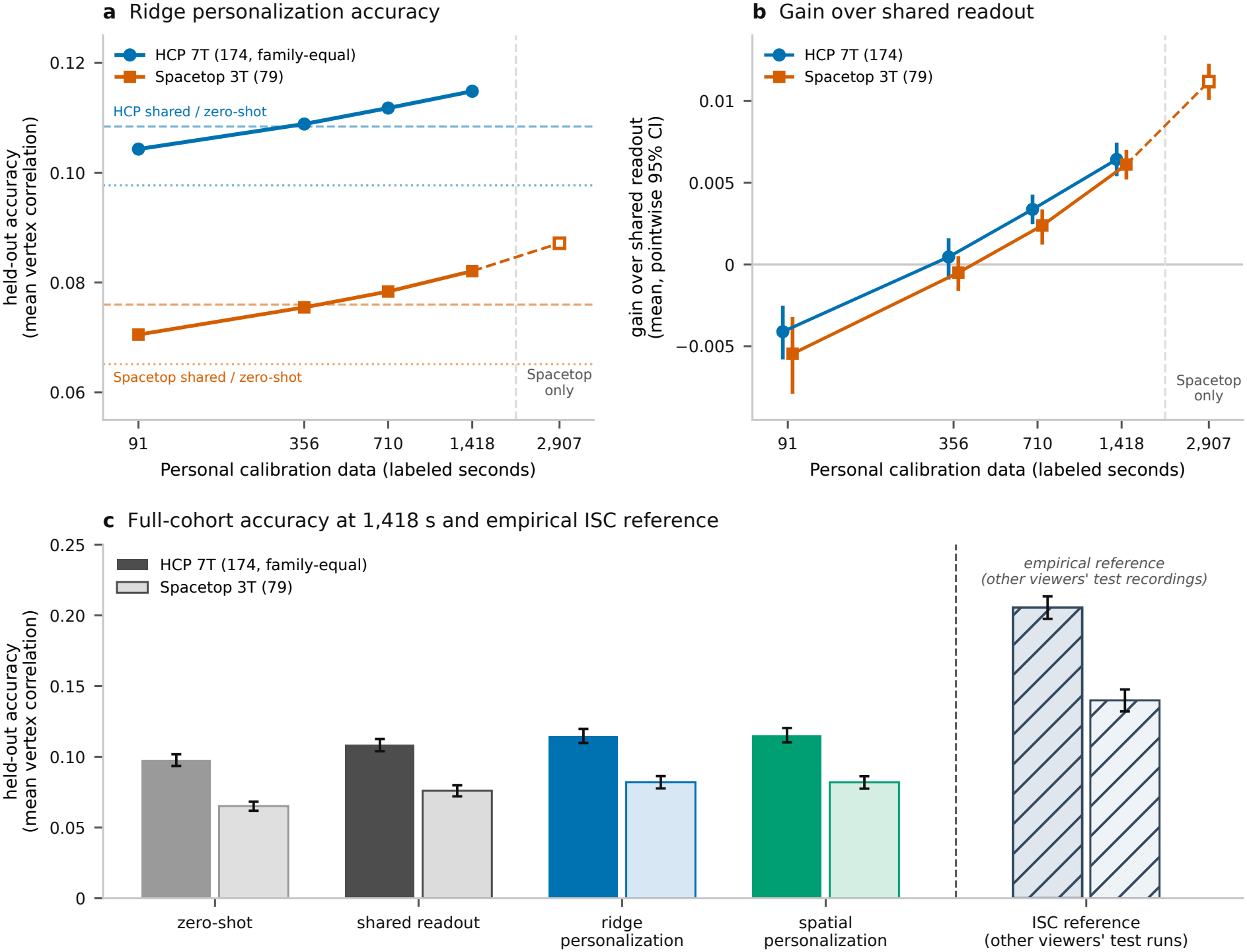
Full-cohort calibration scaling and empirical shared-response reference. (a) Held-out accuracy of ridge personalization across 91, 356, 710 and 1,418 labeled calibration seconds in the full HCP cohort (174 participants across 89 families, family-equal mean) and Spacetop (79 participants), plus Spacetop’s secondary 2,907-s endpoint (open square). Horizontal lines show the cohort shared-readout (dashed) and zero-shot (dotted) baselines. (b) Pointwise paired gains over the shared readout with pointwise 95% bootstrap intervals; exact values appear in Supplementary Table 7. Thirty-person HCP comparisons including spatial personalization, ridge personalization + LP-FT and the individual FIR encoding model appear in Supplementary Fig. 2 and Supplementary Tables 5 and 6. (c) Full-cohort mean accuracy at 1,418 s with 95% bootstrap intervals across zero-shot, shared readout, ridge personalization, spatial personalization and the empirical intersubject correlation (ISC) reference. Error bars summarize cohort variability per arm rather than paired contrasts (Fig. 2a). The hatched ISC bars use other viewers’ measured recordings to the test movies and serve as an empirical benchmark rather than a prediction method.

Across the four calibration amounts in the 30-participant HCP sample, ridge personalization improved upon the shared readout by 0.0023 (95% CI 0.0010 to 0.0035; Holm-adjusted *p* = 0.0063; 25 of 30 participants), rising from pointwise intervals that included zero at 91 and 356 s to 0.0039 at 710 s and 0.0079 at 1,418 s (Supplementary Table 6). Over the same amounts, spatial personalization reduced accuracy relative to the shared readout at 91 and 356 s before gaining at 710 and 1,418 s (Supplementary Fig. 2). Extending the ridge personalization curve to the full HCP cohort (*n* = 174, 89 families) and Spacetop (*n* = 79) confirmed that mean gains increased with calibration data (Fig. 3b, Supplementary Table 7). In full HCP, mean differences relative to the shared readout were −0.0041 (95% CI −0.0058 to −0.0025) at 91 s, 0.0005 (−0.0009 to 0.0016) at 356 s, 0.0034 (0.0025 to 0.0043) at 710 s and 0.0064 (0.0054 to 0.0074) at 1,418 s. In Spacetop, corresponding differences were −0.0055 (−0.0079 to −0.0032), −0.0005 (−0.0016 to 0.0005), 0.0024 (0.0012 to 0.0034) and 0.0061 (0.0052 to 0.0070), rising to 0.0112 (0.0101 to 0.0123; all 79 participants) at 2,907 s. Because negative differences at 91 s offset positive gains at higher budgets, the log-budget area over the matched 91 to 1,418-s interval included zero in both full cohorts (HCP 0.0008, 95% CI −0.0002 to 0.0017, *p* = 0.102; Spacetop −0.0002, −0.0011 to 0.0007, *p* = 0.705). In both cohorts, 710 s was the first sampled budget with a positive pointwise 95% interval, illustrating that individual calibration requires sufficient data rather than establishing an exact duration threshold. These findings highlight the importance of population pooling when individual calibration data are scarce. We also compared ridge personalization in the 30 HCP confirmation participants with a conventional encoding model fitted independently to each participant using ridge regression on TRIBE v2’s 11,008 input features at five temporal delays ranging from 3 to 7 seconds, with a regularization penalty selected separately for each vertex [3, 4]. Across the four calibration amounts, ridge personalization outperformed this model by 0.0731 (95% CI 0.0671 to 0.0787; Holm-adjusted *p* = 0.0005) in all 30 participants. The individual encoding model performed below the zero-shot prediction at every calibration amount, reaching an accuracy of 0.0527 at 1,418 seconds (Supplementary Fig. 2). Including multiple temporal delays improved its accuracy by 0.0040 to 0.0083 relative to a single 5-s delay (Supplementary Table 6). Importantly, the individual encoding model uses only the target participant’s data, whereas ridge personalization leverages a shared readout fitted to 139 to 141 other participants. Thus, this comparison evaluates the practical benefit of the two modeling procedures rather than isolating the contribution of their respective feature representations.

### Empirical shared responses substantially outperform personalized predictions

To contextualize the magnitude of individual calibration gains, we used the mean measured response of the out-of-fold population to the same test movies as a reference for each participant. The accuracy of this reference, evaluated using the same metric as the model predictions, corresponds to the participant’s intersubject correlation [1] (Methods). TRIBE v2’s original evaluation reports a similar measure as group-predictivity [7]. Importantly, this reference uses neural recordings from other viewers watching the test movies and therefore provides an empirical benchmark for shared stimulus-locked responses, rather than a prospective prediction method or an upper bound on prediction accuracy.

In the full HCP cohort, the empirical shared response reached an accuracy of 0.2055 (family-equal mean; Fig. 3c), exceeding ridge personalization by 0.0907 (95% CI 0.0867 to 0.0945) in 172 of 174 participants and all 89 family units. Individual calibration accounted for only 6.6% of the difference between the shared readout and the empirical reference. Similar results were observed in the original 30-participant HCP confirmation, where the reference reached 0.2044 and exceeded ridge personalization by 0.0906 (95% CI 0.0837 to 0.0973) in all participants. In Spacetop, the empirical shared response reached 0.1399 (Fig. 3c), exceeding ridge personalization by 0.0579 (95% CI 0.0540 to 0.0616) at 1,418 labeled seconds and by 0.0528 (95% CI 0.0489 to 0.0565) at 2,907 labeled seconds in all 79 participants.

At 1,418 labeled seconds, the empirical reference’s accuracy advantage over ridge personalization was approximately an order of magnitude larger than the individual calibration gain (14.1-fold in the full HCP cohort, 11.5-fold in the HCP confirmation, and 9.5-fold in Spacetop). Moreover, applying each participant’s spatial personalization map to the empirical shared response in the HCP confirmation further improved its accuracy by 0.0134 (95% CI 0.0109 to 0.0157), compared with 0.0090 when applied to the shared readout. Together, these findings indicate that substantial shared stimulus-locked neural response structure remains unexplained by TRIBE v2, even after individual calibration. The empirical references were constructed from different numbers of viewers in the two cohorts and were therefore not directly compared.

### Individual calibration gains are distributed across the cortex

The spatial distribution of prediction accuracy following ridge personalization closely resembled that of intersubject correlation, with descriptive spatial correlations across the 18,954 vertices of 0.94 in the full HCP cohort (precisely 0.938 over 89 families) and 0.96 in Spacetop (0.955; Fig. 4, Supplementary Figs. 1 and 4). In contrast, the incremental gains from individual calibration were only weakly associated with intersubject correlation, with spatial correlations of 0.33 in full HCP (0.330) and 0.33 in Spacetop (0.333; Fig. 4d). Mean personalization gains were positive at 94% of cortical vertices in full HCP (94.1%) and 92% in Spacetop (92.3%), indicating that these benefits were not restricted to specific cortical regions. Between the 30-participant HCP sample and Spacetop, the personalization gain maps correlated at 0.49, whereas the intersubject correlation maps correlated at 0.94. Thus, although overall prediction accuracy closely followed the spatial distribution of shared stimulus-locked responses, the incremental benefits of individual calibration exhibited a partially distinct spatial pattern.

**Fig. 4:**
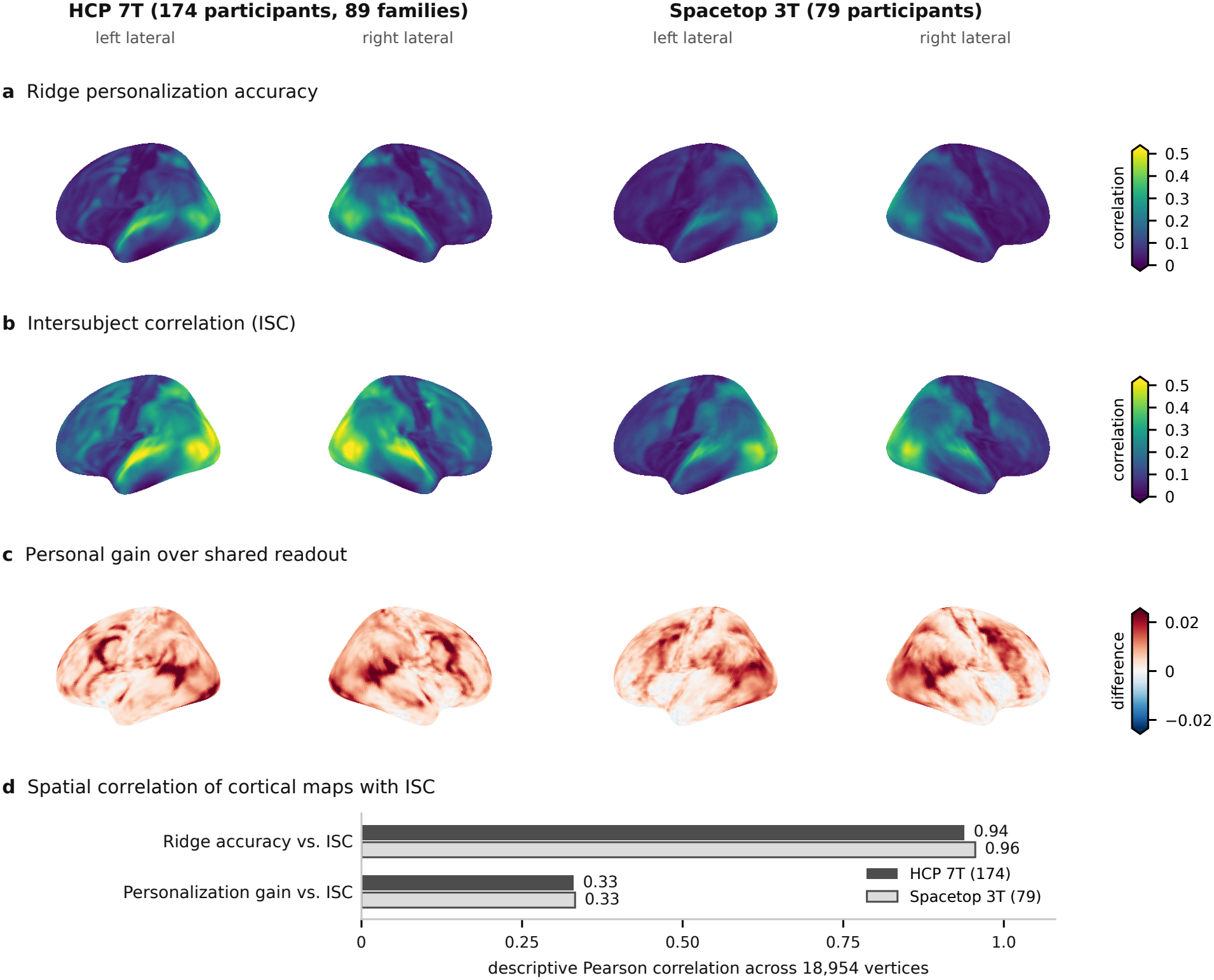
Where on the cortex ridge personalization predicts and adds. Group means at each of the 18,954 cortical vertices on the inflated fsaverage5 surface for the full HCP cohort (174 participants across 89 families, family-equal mean; left) and Spacetop (79 participants; right), with the medial wall in gray. (a) Held-out accuracy of ridge personalization. (b) Intersubject correlation (ISC). (c) Personal gain over the shared readout. Color scales are matched across both cohorts within each quantity: (a) and (b) run from 0 to the common 99th percentile of ISC across cohorts, and (c) is symmetric at the common 99th percentile of absolute gain across cohorts; arrows mark values beyond a scale’s ends. (d) Descriptive spatial correlations across the 18,954 vertices comparing overall accuracy and personalization gain with ISC in both cohorts. Complete four-view surfaces (lateral and medial hemispheres) appear in Supplementary Figs. 1 and 4.

### TRIBE v2’s learned representation improves prediction of shared and individual-specific responses

To examine the predictive utility of TRIBE v2’s learned representation beyond its input features, we repeated the ridge personalization analysis using the 11,008 video, audio and text features entering the encoder. Using the same readout fitting and calibration procedures, with a single 5-s lag and no finite-impulse-response delays, the input-feature baseline achieved a mean accuracy of 0.0621. Ridge personalization using TRIBE v2’s representation exceeded this baseline by 0.0517 (95% CI 0.0455 to 0.0577) in all 30 HCP confirmation participants. This comparison reflects the combined contribution of the encoder’s learned feature transformation and temporal integration.

We next examined whether TRIBE v2’s representation also facilitates prediction of individual-specific cortical responses (Fig. 5, Supplementary Note 4, Supplementary Table 9). For each participant, a low-rank ridge model was fitted to deviations from the group response within Schaefer-1000 cortical parcels using the same calibration data and hyperparameter search for both feature spaces. Individual specificity was quantified as the difference in held-out prediction accuracy between the participant’s own model and another participant’s model. TRIBE v2’s representation increased individual specificity relative to its input features by 0.0191 (95% CI 0.0148 to 0.0232; 76 of 89 family units) in HCP, where both feature sets were centered within clips, and by 0.0218 (95% CI 0.0185 to 0.0251; 75 of 79 participants) in Spacetop, where neither feature set was centered and 15 confound channels were regressed from the targets. A related HCP analysis before within-clip centering revealed a similar relative advantage for predicting the shared group response. Together, these findings suggest that TRIBE v2’s learned representation facilitates prediction of both shared and individual-specific stimulus-locked neural responses.

**Fig. 5:**
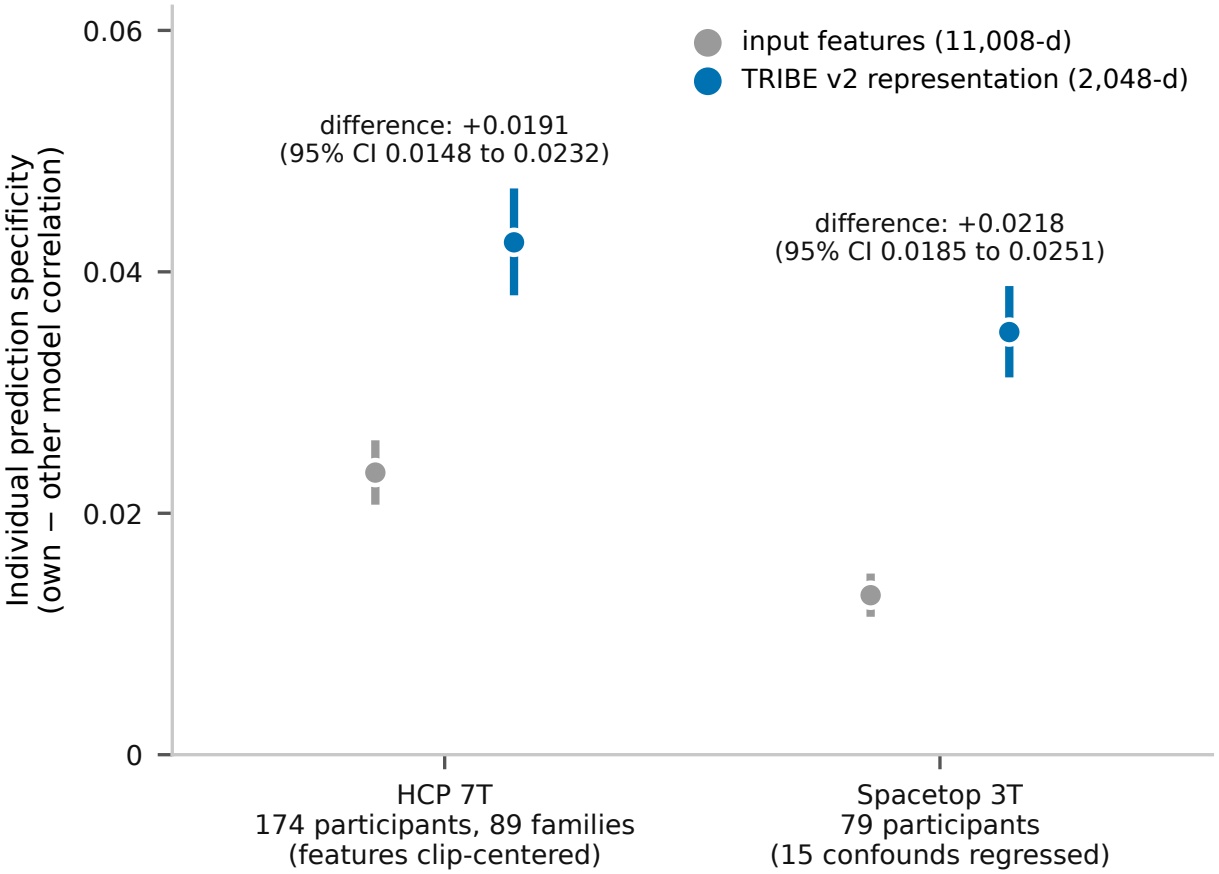
Participant specificity of compact models on the learned representation and its input features. Own-minus-other model correlations on parcel-wise residuals from the group response for the 2,048-dimensional TRIBE v2 representation (blue) and its 11,008-dimensional input features (gray) in the full HCP cohort (174 participants across 89 families, family-equal mean) and Spacetop (79 participants). Error bars indicate 95% bootstrap intervals; labels give the learned-minus-input difference. In HCP both feature sets were centered within each clip, whereas in Spacetop neither was centered and 15 motion and tissue confound channels were regressed out.

### Encoder fine-tuning did not improve upon ridge personalization

We examined whether updating the pretrained encoder could provide additional predictive benefits beyond ridge personalization using three approaches: joint fine-tuning, ridge personalization + LP-FT, and ridge personalization + LoRA (Fig. 2b).

First, we reconstructed TRIBE v2’s original joint fine-tuning procedure [7], updating all encoder weights after the frozen feature extractors and the participant-specific readout blocks for one epoch. Both joint fine-tuning and ridge personalization used the same population and individual calibration recordings, although their initialization and hyperparameter selection procedures differed (Methods, Supplementary Table 10). Joint fine-tuning improved upon the zero-shot prediction by 0.0053 (95% CI 0.0028 to 0.0078; *p* = 0.0004; 24 of 30 participants), consistent with the direction of the original TRIBE v2 findings. However, its accuracy was lower than that of ridge personalization by 0.0104 (95% CI 0.0074 to 0.0133; *p* = 0.0001), with only 2 of 30 participants benefiting relative to ridge personalization. Joint fine-tuning also yielded a smaller own-versus-other-participant advantage (0.0016, 95% CI 0.0011 to 0.0021) than ridge personalization (0.0089).

Second, we tested whether fine-tuning initialized from the ridge personalization solution could further improve prediction using ridge personalization + LP-FT [18]. Learning rates and numbers of optimizer steps, including zero updates, were selected by validation within each participant’s calibration recordings (Methods). Prediction accuracy closely followed that of ridge personalization across all four calibration amounts (Supplementary Fig. 2). The normalized area under the difference curve favored ridge personalization by 0.00044 (95% bootstrap interval 0.00009 to 0.00083; Holm-adjusted *p* = 0.052), but this difference was not statistically resolved after correction for multiple comparisons. Optimization diagnostics and comparisons at individual calibration amounts are reported in Supplementary Table 11 and Supplementary Fig. 3.

Finally, to examine a broader range of encoder adaptation strategies, we evaluated twelve configurations involving full encoder updates or low-rank adapters [19] using validation within the calibration recordings of the 30 HCP participants. The selected configuration, using rank-8 adapters (ridge personalization + LoRA), was subsequently evaluated in 79 Spacetop participants (Methods). Starting from ridge personalization, the number of optimization steps was selected using validation across the two calibration sessions. At 2,907 labeled seconds, HCP-selected LoRA reduced held-out accuracy relative to ridge personalization by 0.0013 (95% CI 0.0003 to 0.0025; *p* = 0.014), with improvements in only 23 of 79 participants. Similar results were obtained at 1,418 labeled seconds and when requiring at least one optimization step (Supplementary Table 13).

Together, these comparisons provide no evidence that updating the pretrained encoder improves upon ridge personalization under the tested calibration conditions.

## Discussion

Our findings demonstrate that a population-trained brain foundation model can support individualized predictions of cortical responses to naturalistic stimuli without modifying its pretrained encoder. Across two independent neuroimaging cohorts, fitting a shared readout to other participants’ responses improved upon TRIBE v2’s zero-shot predictions, and incorporating individual calibration data provided an additional benefit. This improvement was observed in 169 of 174 HCP participants and 77 of 79 Spacetop participants, with similar mean gains across cohorts despite differences in stimuli, acquisition protocols, and preprocessing. Importantly, these gains were specific to the individual: corrections estimated from other participants did not reproduce the benefits of a participant’s own calibration data. Together, these findings highlight the complementary roles of population pooling and individual calibration in adapting brain foundation models to individual viewers.

A central question in developing population-trained brain models is whether representations optimized across individuals retain the capacity to predict systematic differences between individuals. Our comparison of TRIBE v2’s learned representation with its upstream video, audio, and language features suggests that training on neural responses produces a representation from which individual-specific stimulus-locked responses are more readily accessible to a regularized linear readout. This advantage was observed in both cohorts, despite the fact that the representation itself is identical across viewers of the same stimulus. Thus, individual specificity arises through the mapping between a shared stimulus representation and each participant’s neural responses, rather than through participant-specific information encoded in the stimulus representation itself. However, TRIBE v2’s representation also facilitated prediction of shared responses, indicating that its advantage is not exclusive to individual differences. Furthermore, the comparison reflects the combined contributions of learned feature transformation, temporal integration, and dimensionality reduction.

Individualized predictions can be obtained through multiple forms of adaptation. Ridge personalization regularizes a participant-specific encoding model toward a population-derived solution, whereas spatial personalization transforms the shared prediction to account for individual differences in cortical functional topography. Both approaches build upon established techniques in neural encoding and functional alignment [3, 4, 8, 9]. Related approaches have also adapted shared encoders through participant-specific embeddings or deviations from shared responses [13, 15]. In both full cohorts at 1,418 s, ridge and spatial personalization yielded improvements of similar magnitude, and both were specific to the participant. However, in the 30-participant HCP sample where spatial personalization was tested across calibration amounts, their dependence on the amount of calibration data differed: ridge personalization appeared more robust when individual data were scarce, whereas spatial personalization became beneficial with larger amounts of calibration data. These observations raise the possibility that individualized prediction could benefit from combining adaptation of stimulus-response mappings with adaptation of functional topography. Whether these approaches capture overlapping or complementary aspects of individual variability remains to be determined.

Despite the consistent benefits of individual calibration, our findings also reveal a substantial limitation of the foundation model. Overall prediction accuracy closely followed the cortical distribution of intersubject correlation, whereas the incremental benefits of individual calibration were less strongly associated with this distribution. More importantly, other viewers’ measured responses to the same test movies substantially outperformed personalized model predictions: at 1,418 s, the mean accuracy gap between this empirical reference and ridge personalization was approximately an order of magnitude larger than ridge personalization’s mean gain over the shared readout (14.1-fold in the full HCP cohort and 9.5-fold in Spacetop). This ratio compares two correlation differences and does not quantify a proportion of unexplained neural variance or a model ceiling. Although this empirical reference requires neural recordings from other viewers watching the test stimuli and therefore cannot serve as a prospective prediction method, it highlights considerable shared stimulus-locked neural response structure that remains unexplained by TRIBE v2. Moreover, spatial personalization further improved predictions based on these empirical shared responses in the 30-participant HCP sample, suggesting that improvements in shared-response modeling and individual adaptation may be complementary. These findings indicate that improving individualized neural prediction will require not only effective personalization strategies but also more accurate modeling of the neural responses shared across individuals.

Updating the pretrained encoder did not provide additional predictive benefits over ridge personalization under the conditions examined here. This is consistent with observations in machine learning that adapting linear readouts of pretrained representations can outperform full fine-tuning under certain data and distribution-shift conditions [18]. Joint fine-tuning yielded lower accuracy and weaker participant specificity than ridge personalization. Neither ridge personalization + LP-FT [18] nor ridge personalization + LoRA [19] improved held-out prediction. These findings suggest that, when personal calibration data are limited, adapting a regularized readout may be preferable to updating a high-dimensional pretrained encoder. However, our comparisons were restricted to particular optimization procedures and calibration amounts. Differences in initialization, target preprocessing, and hyperparameter selection also complicate direct comparisons with the original TRIBE v2 fine-tuning procedure (Supplementary Table 10). Consequently, our results should not be interpreted as evidence against fine-tuning more generally, particularly when larger amounts of individual neuroimaging data are available.

Several limitations warrant consideration. First, we evaluated one foundation model across two neuroimaging cohorts, and the generalizability of our findings to other architectures and stimulus domains remains unknown. Second, although the primary ridge personalization findings, the ridge learning curves and the 1,418-s spatial personalization comparisons extended across the full HCP cohort and Spacetop, joint fine-tuning, ridge personalization + LP-FT and the spatial personalization learning curve across shorter budgets were evaluated in the 30-participant HCP confirmation sample. Third, the participant specificity of calibration gains does not establish their biological origin. These gains may reflect individual differences in functional topography, stimulus processing, hemodynamics, or other stable participant characteristics. Future work should investigate how these sources contribute to individualized predictions and whether the resulting predictions relate to behavior. Finally, the calibration amounts examined here represent labeled observations selected from fully acquired and preprocessed recordings, rather than independently acquired scans of different durations.

In conclusion, our findings establish that frozen representations from a population-trained brain foundation model can be adapted to improve individual-specific neural prediction across independent cohorts. The benefits of personalization increase with the availability of individual calibration data and do not require updating the pretrained encoder under the conditions tested here. At the same time, the substantial gap between model predictions and empirical shared neural responses identifies an important opportunity for future brain foundation models: improving the representation of shared stimulus-locked neural activity while preserving the capacity to model systematic differences between individuals.

## Methods

### Ethics

This is a secondary analysis of existing de-identified data. HCP Young Adult data were collected by the WU-Minn HCP consortium under a protocol approved by the Washington University institutional review board, with written informed consent from every participant. Restricted pedigree variables were accessed under the HCP Restricted Data Use Terms. The Spacetop study was approved by the Dartmouth College institutional review board (CPHS STUDY00031937), and participants provided written consent for participation and sharing of de-identified data [16]. The secondary analysis of Human Connectome Project data was reviewed by the Stanford University Institutional Review Board.

### Data and family-aware folds

We analyzed the four 7T movie runs of the HCP Young Adult study [17, 20], using the released Atlas_MSMAll_hp2000_clean dense time series, which combine the HCP surface pipeline, multimodal surface registration, a 2000-second high-pass filter and ICA-FIX denoising [21–23]. The calibration runs, MOVIE1 and MOVIE2, and the test runs, MOVIE3 and MOVIE4, were acquired on different days. This split follows TRIBE v2’s original fine-tuning evaluation, which trained on half of each participant’s data [7]. Every method used this one assignment of runs; the runs were not rotated. The cohort comprised 174 participants with complete movie runs who appear in the restricted pedigree table. Family units were defined by mother identifier, giving 89 units; connected components over the maternal, paternal and HCP family identifiers recover the same 89 units. Five outer folds held whole family units and were balanced by participant count, so relatives never fell in different folds.

Each run joins several ordinary film clips, separated by fixation periods and followed by a repeated test–retest clip. We retained the ordinary clips and excluded the fixation periods and the test–retest clip, so the calibration and test runs contain different movies. Except for the individual finite-impulse-response (FIR) encoding model described below, stimulus second *τ* was paired with the response at *τ* + 5 seconds within each clip, by trimming, not wrapping. TRIBE v2 was trained on four other datasets with 25 participants; HCP contributed no training data [7].

### Cortical targets

Each run’s cortical time series was resampled from the fs_LR 32k surface to fsaverage5, the 20,484-vertex surface predicted by TRIBE v2, with Connectome Workbench [24] using adaptive barycentric resampling with vertex-area correction. Each vertex time series was then linearly detrended and z-scored within run [25]. The 18,954 vertices outside the medial wall were fitted and scored. Retained rows numbered 698 and 720 in the calibration runs MOVIE1 and MOVIE2 and 692 and 703 in the test runs MOVIE3 and MOVIE4.

### Participants

The 30 participants of the adaptation analyses were selected by a rule fixed before any fitting. Family units were excluded if they contained any of the 60 people whose outcome under a personal calibration had been examined before: the 30 participants and two development participants of the separate per-participant study (Supplementary Note 9, Supplementary Table 14), and the 36 test participants of an earlier analysis of rest-based alignment, 8 of whom were also in that study. This left 47 eligible units. One representative per unit, the smallest identifier, was taken, and the first 30 in ascending order with all four movie runs were selected, and the other 17 representatives were kept in reserve until the full-cohort evaluation. The selected participants lay in outer folds 2 to 5, which held 6, 9, 8 and 7 of them. They were not naive to earlier analyses of the cohort. Each had been a training participant of the rest-based alignment analysis, whose group response included their MOVIE4 data, and, like every cohort participant, each entered cohort-wide analyses of compact participant-specific encoding models that were scored in aggregate on held-out runs including MOVIE3 and MOVIE4.

The full-cohort extension evaluated zero-shot prediction, the shared readout, ridge personalization (across 91, 356, 710 and 1,418 s), spatial personalization (at 1,418 s) and the intersubject correlation reference on all 174 HCP participants across all 89 family units, using the same calibration, validation and family-fold rules. All five shared readouts and all 174 full-budget personal ridge corrections were fitted and frozen by hash before the remaining 112 held-out targets were built; the full-cohort ridge learning curves and spatial personalization maps were fitted and frozen by hash in a separate follow-up protocol before held-out test targets were scored. Of the 174 participants, 60 had individual personal-calibration or rest-alignment outcomes examined in earlier analyses (forming 42 family units with 22 relatives). The remaining 47 eligible units contain 92 participants (47 representatives and 45 relatives).

### Encoder representation and input features

We used the released facebook/tribev2 checkpoint (configuration snapshot f894e78, code commit 38b3db0) with the frozen video, audio and text extractors and the layer selection of its configuration (vjepa2-vitg-fpc64-256, w2v-bert-2.0 and Llama-3.2-3B, read at 2 Hz) [7]; word timings for the text came from WhisperX transcripts of each run. The representation is the 2,048-dimensional input of the released average-subject readout, computed in non-overlapping 100-s windows and pooled to one sample per second by the model’s own temporal pooling. The input features are the 11,008 pre-fusion video, audio and text features that TRIBE v2 itself receives, pooled in the same way. Ridge regressions standardized each feature with its mean and standard deviation over the 1,418 calibration rows and fitted one intercept per vertex.

### Adaptation methods

#### Zero-shot prediction

The released model’s prediction for an unseen subject, from the readout that its checkpoint provides for that case, computed in the same windows and scored with the same pairing of stimulus and response. TRIBE v2 was trained on volumetric responses projected to fsaverage5, whereas the targets here are surface responses resampled to fsaverage5, so a readout fitted to these targets can also gain by matching their preprocessing.

#### Shared readout

For each outer fold, the group response was the mean target of every cohort participant outside the fold, between 139 and 141 people. A ridge regression from the standardized representation to the group response was fitted on the 948 rows of the five calibration clips other than the second clip of each calibration run. One penalty for all vertices was chosen from 10^0^ to 10^10^ in powers of ten on those two validation clips (470 rows), and the readout was not refitted on them, and the chosen penalty was 10^5^ in each of the five outer folds. The same shared readout served every participant of the fold.

#### Ridge personalization

The participant’s residual from the shared prediction was computed on all 1,418 calibration rows, which include the shared readout’s own training clips. A ridge regression from the standardized representation to this residual used one penalty for all vertices, from the same grid, chosen to maximize mean accuracy when the correction was fitted on one calibration run and evaluated on the other, averaged over both directions, with ties going to the smaller penalty. The correction was then refitted on both runs and added to the shared prediction. In the 30 confirmation participants, the selected penalties were 10^6^ for 16 participants, 10^7^ for 10, 10^8^ for one and 10^10^, the top of the grid, for three, whose correction is close to zero. Across all 174 participants, they were 10^5^ for one participant, 10^6^ for 100, 10^7^ for 50, 10^8^ for four and 10^10^ for 19. This selection and refit rule was developed on the participants of the separate study, where a correction whose penalty was chosen on the two validation clips without refitting had lowered accuracy below the shared readout (Supplementary Note 9); the confirmation protocol then fixed the procedure, the participants and the decision rule before any fit.

#### Spatial personalization

For each participant, an orthogonal Procrustes transform [26] was estimated in a searchlight of 20-mm radius centered on every valid vertex, from the participant’s calibration response to the group response over the same rows, with both z-scored across time.

Reflections were allowed and scaling was not; a ridge of 10*^−^*^10^ in the polar solution made directions that the data leave undetermined default to the identity. For Spacetop, vertices whose calibration response had zero variance in a participant’s 1,418-s calibration subset (148 to 215 per participant) were masked out during calibration standardization and searchlight Procrustes solving, with a deterministic identity fallback if fewer than two active vertices remained in a searchlight; all 18,954 valid vertices were retained during scoring so comparisons with ridge personalization used identical scoring denominators. The searchlight transforms were summed into one cortical mapping without normalization by coverage, as in searchlight hyperalignment [9], and the shared prediction was mapped into the participant’s cortex through its transpose. Each participant was aligned in one step to the group response, whereas searchlight hyperalignment builds its common space by iterative alignment. The radius was fixed in advance, and no parameter was tuned or smoothing applied. On synthetic data the procedure recovered a permuted spatial layout, and aligning the group response to itself returned the identity up to scale.

#### Joint fine-tuning

We reconstructed TRIBE v2’s fine-tuning with the released code and configuration (Supplementary Note 5). Its rank-128 adaptation gives a shared projection to 128 dimensions and, for each participant, a readout block of 128 × 20,484 weights with one bias per vertex, initialized from the readout that the checkpoint provides for unseen subjects. Every parameter after the frozen feature extractors was trained for one epoch with Adam (learning rate 10*^−^*^4^, no weight decay), a one-cycle schedule with a 10% warm-up, batches of eight 100-s windows, modality dropout of 0.3, subject dropout of 0.1, mean squared error over retained rows and valid vertices, and no early stopping. Where the paper’s text differs from the released configuration, stating AdamW, batches of 16 and a linear warm-up followed by cosine decay, these settings follow the configuration. One model was trained for each evaluation participant and seed, on the participant’s population (the same people as their shared readout’s group response) together with the participant. The participant’s own readout block predicted the test runs, and accuracy was averaged over the three seeds.

#### Input-feature baseline

The original evaluation of TRIBE v2 compared it with encoders that receive the same embeddings through finite-impulse-response delays [7]. Here the shared readout and the personal correction were refitted on the standardized input features with the same grids and selection rules, with the single 5-s lag of every method and no such delays.

#### Individual FIR model

A conventional encoding model was fitted to each participant’s own responses [3, 4]: a ridge regression from the standardized input features at stimulus seconds *τ* − 3 to *τ* − 7 to the response at second *τ* , 55,040 columns, in which a delay reaching before the start of its clip was set to the calibration mean. Each vertex had its own penalty from the same grid, chosen by the mean over both directions of that vertex’s correlation on the left-out calibration run, and the model was refitted on both runs. A single-delay version used the 5-s lag alone. Neither uses another participant’s data.

#### Ridge personalization + LP-FT

Following linear probing then fine-tuning [18], the model was the released encoder after the frozen feature extractors, that is the modality projectors, the transformer and the linear layer whose pooled output is the 2,048-dimensional representation (135,233,681 parameters), followed by one affine readout to the 18,954 valid vertices (38,836,746 parameters) in place of the released average-subject readout. The readout was set exactly to the shared readout plus the personal ridge correction fitted at the same amount, so the model before any update reproduced ridge personalization; its returned test-run predictions at step 0 matched ridge personalization within a relative difference of 10*^−^*^6^. Encoder and readout were trained together with AdamW, weight decay 0.01 on all parameters, an encoder learning rate of 10*^−^*^6^ or 10*^−^*^5^ and a readout learning rate of one tenth of it, a linear warm-up over four steps, batches of at most four 100-s windows, and the mean squared error over the amount’s labeled rows and valid vertices, without dropout and with deterministic GPU algorithms. The encoder processed whole windows, including stimulus seconds outside the amount, but only labeled rows entered the loss. The number of steps (0, 1, 2, 4, 8, 16 or 32) and the learning rate were selected by nested validation: each calibration run in turn served for training, starting from a readout whose correction had been fitted to that run alone with its penalty chosen by leaving one of its clips out, and the other run for validation. The shared readout in these inner folds was the one fitted to both calibration runs, so validation started from a fit to other participants’ responses to the validation movies, which favors keeping the initial solution; the fine-tuning confirmation instead rebuilt the shared readout from the training run alone. The first candidate within 10*^−^*^6^ of the best mean validation accuracy was taken, so ties went to fewer steps, step 0 first. The model was then refitted from the full-amount readout on both runs at the selected setting with three seeds, and accuracies were averaged over the seeds; when step 0 was selected, the ridge personalization prediction was used. The model’s temporal pooling was computed as the equivalent mean over pairs of samples, whose gradient is deterministic on the GPU.

### Calibration amounts

The 30-participant follow-up analyses used four nested amounts of each participant’s calibration data: the first ⌈*f L*⌉ retained rows of each calibration clip of *L* rows, for *f* = 1*/*16, 1*/*4, 1*/*2 and 1, giving 91, 356, 710 and 1,418 labeled seconds, the same rows for every participant and method. Every personal penalty and every selection was computed within the amount, by leaving one calibration run’s rows out, and each method was then refitted on both runs’ rows; the group responses, the shared readouts and their penalties used all calibration rows at every amount. The amounts count labeled seconds, not scan time: every run was preprocessed in full, and the stimulus features were standardized over all 1,418 calibration seconds, identically for every method. Each participant’s difference curve was summarized by its normalized trapezoidal area over the natural logarithm of the amount, which weights the four amounts by 0.248, 0.374, 0.252 and 0.126.

In the full-cohort follow-up extension, we extended the ridge personalization learning curve over those same four budgets to all 174 HCP participants (reusing the full-budget fits at 1,418 s and fitting 91, 356 and 710 s with identical calibration-feature scaling and leave-one-run-out penalty selection) and to all 79 Spacetop participants (nested session prefixes of 46/45, 178/178, 355/355 and 709/709 rows across sessions 1 and 2, plus 2,907 s as a separate secondary endpoint excluded from the 91 to 1,418-s log-budget area summary), alongside spatial personalization at 1,418 s in both full cohorts.

Where applicable, personal hyperparameters were selected within each calibration amount by holding out one calibration run in HCP or one calibration session in Spacetop, and the selected models were subsequently refitted using both runs or sessions. The group responses and shared readouts were held fixed across calibration amounts, using the full set of calibration recordings and the training and validation split described above.

### Accuracy and statistics

Accuracy was the mean over the two test runs in HCP and five test runs in Spacetop of the mean over vertices of the Pearson correlation between predicted and measured responses across retained rows. Contrasts were paired differences within participant. Intervals are 95% percentile bootstraps over 10,000 draws that resample family units; each confirmation participant came from a different unit, so they are equivalent to participant bootstraps. Tests are two-sided sign-flip tests over 10,000 draws, whose smallest attainable *p* is 0.0001. These intervals and tests describe variation across participants for the observed test movies, with the fitted population readouts held fixed. The spatial personalization, joint fine-tuning and input-feature comparisons each had one primary contrast and a reading rule fixed in its protocol before scoring; secondary contrasts are descriptive. The two calibration-amount protocols fixed five primary contrasts and corrected them together by the Holm method: the areas of the correction minus the shared readout and of ridge personalization minus the FIR model and minus LP-FT; ridge personalization at 356 seconds minus LP-FT at 1,418 seconds; and the area of the same correction on a second encoder, which was not run because that encoder’s stored features did not pass a prespecified check of alignment with the stimulus, and which entered the correction with *p* = 1. A primary contrast counted as resolved only if its Holm-adjusted *p* was below 0.05 and its interval excluded zero on the same side. A difference at a single amount is called resolved when its pointwise 95% interval excludes zero, without correction for multiplicity; for LP-FT, a simultaneous 95% band over the four amounts used the 95th percentile of the largest standardized bootstrap deviation. Comparisons with another person used the other evaluation participants of the same fold, 5 to 8 per participant, all from different family units: their correction or map was applied to the participant’s own shared prediction, and their fine-tuned model and readout block replaced the participant’s.

For the full HCP cohort, we averaged paired differences within each family unit and then across the 89 family units. We resampled whole family units for 95% percentile bootstrap intervals and flipped signs at the family level for two-sided tests (10,000 draws each). A sensitivity analysis weighted participants equally and used a family-cluster bootstrap ratio estimator. In the full cohort, comparisons with another person averaged scores over every same-fold nonrelative donor, whereas the original confirmation preserved its original 5-to-8-donor pool. Neighboring vertices’ similarity was the mean correlation between the predicted time series of adjacent valid vertices (excluding edges incident to zero-variance target columns in Spacetop). Supplementary Table 15 lists each method’s fitted parameters and the compute recorded for each fitting stage: GPU time from per-job allocation ledgers or from timers inside the jobs, and the CPU methods’ wall-clock time from their fit records.

### Replication in Spacetop

#### Cohort and split

The Spacetop alignvideo task [16] provided 79 participants with all 13 movie runs over four sessions, acquired at 3T with a repetition time of 0.46 seconds and preprocessed with fMRIPrep in fs_LR space. The cohort and its five outer folds, of 16, 16, 16, 16 and 15 participants, were inherited unchanged from earlier analyses of this cohort, with no replacement, motion exclusion or censoring. Spacetop releases no pedigree, so participants were the resampling unit. Sessions 1 and 2 served for calibration, with 29 clips and 2,907 labeled seconds, and sessions 3 and 4 for testing, with five runs of 19 other clips and 1,820 labeled seconds; for every participant, the calibration and test sessions fell on different days.

#### Targets and representation

Each run’s dense time series was high-pass filtered with the HCP 2000-s filter, resampled to the same 18,954 fsaverage5 vertices with the Workbench operator used for HCP, averaged into one-second rows aligned to the participant’s logged clip onsets, with stimulus second *τ* paired with the response at *τ* + 5 seconds, and z-scored within run. The primary targets were then regressed on 24 head-motion parameters, framewise displacement, white-matter and cerebrospinal-fluid signals with their differences and squares, and one indicator per clip, and z-scored again; an unregressed arm omitted this step. Unlike the HCP data, these had no ICA-FIX denoising and were registered with MSM-sulc rather than MSMAll. Between 148 and 215 vertices per participant had constant signal in the fMRIPrep surface output, 104 of them in every participant; a constant vertex scored 0 for every method. The representation was the same 2,048-dimensional one, pooled within each clip rather than in 100-s windows and standardized over all calibration rows.

#### Methods

The zero-shot prediction used the released readout for an unseen subject, as in HCP. Each fold’s shared readout was fitted to the mean calibration response of the 63 or 64 participants outside the fold, on 1,611 rows, with its penalty chosen on the second retained clip of each calibration run (1,296 rows); the penalty was 10^5^ in every fold. The correction was fitted to 1,418 labeled seconds, 709 from each calibration session: whole clips in a fixed order, then the start of the next clip up to exactly 709 rows. Its penalty was chosen by fitting on one session and evaluating on the other, in both directions, so a different day was held out rather than a run, and the correction was then refitted on both sessions. The selected penalty was 10^6^ for 63 participants, 10^7^ for 14, 10^5^ for one and 10^10^, the top of the grid, for one. The same procedure with all 2,907 seconds was a secondary contrast. Comparisons with another person used the other 14 or 15 members of the participant’s fold.

#### Decision rule

The primary contrast was the correction at 1,418 seconds minus the shared readout on the confound-regressed targets, with a 95% percentile bootstrap over participants and a two-sided sign-flip test, each over 10,000 draws. The outcome was “replicated” if the interval’s lower bound was above zero and its upper bound not below 0.0020, the bound of the HCP confirmation protocol’s “not replicated” outcome, half the gain estimated in its development; “positive but below threshold” if the lower bound was above zero and the upper bound below 0.0020; “not replicated” if the lower bound was not above zero and the upper bound was below 0.0020; and “inconclusive” otherwise. The *p*-value was reported but was not part of the rule. In a synthetic dry run, a correction fitted to data without individual signal gained a small, consistent amount by refining the shared estimate, so whether the gain was specific to the person was read from the own-minus-other contrast. The other contrasts were descriptive, and the protocol fixed in advance that the regressed primary would decide if the two arms disagreed.

### Amendments and disclosure

The protocol was amended five times, each time before any test-session target existed and with what had been seen recorded (Supplementary Note 11). None changed the primary contrast, the thresholds, the cohort, the split, the methods or the separation of calibration and test data. The calibration fit was hashed and its record committed before any test-session target was built. The 79 participants were not naive to the cohort: all had entered earlier cohort-wide analyses of participant-specific residual encoding models in cortical parcels, scored on held-out sessions that included sessions 3 and 4. This contrast had not been computed in Spacetop before.

### Prediction of individual-specific responses

To compare the accessibility of individual-specific stimulus-locked responses across feature representations, we fitted low-rank ridge encoding models using either TRIBE v2’s 2,048-dimensional representation or its 11,008-dimensional input features. The models predicted participant-specific deviations from the group response within cortical parcels (Schaefer-1000 parcellation), using identical calibration data and hyperparameter selection procedures for both feature spaces. In HCP both feature sets were centered within each clip, whereas in Spacetop neither feature set was centered and 15 motion and tissue confound channels were regressed from the targets. Individual specificity was quantified as the difference in held-out prediction accuracy between models fitted to the target participant and models fitted to other participants. The analysis was performed in both HCP and Spacetop. Full details of the residual definition, parcellation, model fitting, donor selection and statistical inference are provided in Supplementary Note Supplementary Note 4.

### Fine-tuning confirmation

### Design

The protocol, reviewed before any code was written, fixed a development phase on the 30 HCP participants and a single test on the 79 Spacetop participants. Every arm started from the participant’s ridge personalization solution, folded into an affine readout of the pooled hidden state so that step 0 reproduced it exactly. The arms updated every encoder weight after the frozen feature extractors, or low-rank adapters on the query, key, value and output projections of the eight attention layers with the encoder frozen [19]; the readout was updated in both, at a tenth of the encoder or adapter learning rate. Optimization used AdamW with weight decay 0.01, a four-step warm-up and a constant rate, at most four windows per batch and checkpoints from 1 to 512 steps. *Development.* At 1,418 labeled seconds, each recipe was trained in both inner folds (one calibration run for training, the other for validation), with ridge personalization of each inner fold rebuilt from that fold’s training run alone. The training run supplied the 698 (MOVIE1) or 720 (MOVIE2) labeled rows of the LP-FT analysis; the protocol lists their mean, 709, for both folds. A recipe’s score was the mean over participants of the best mean validation accuracy over the two folds at a common positive step. The 12 recipes (four rates for the full encoder and for adapters of rank 8 and 32) were scored once; no held-out run was read.

### Test

In Spacetop, the selected recipe started from each participant’s ridge personalization solution at 2,907 and at 1,418 seconds. The number of steps, including none, was chosen by validation across the two calibration sessions, again with ridge personalization rebuilt within each fold; the selected step was then refitted on both sessions with three seeds, whose accuracies were averaged. In the nested solutions, the stimulus features were standardized over the training session’s calibration rows, and one shared readout per outer fold and training session served both amounts, since the shared readout does not depend on the amount. Two further policies used the same selection: the best positive step, and training of the readout alone. All returned predictions were fixed by hash before any test target was read and scored once. The primary contrast was the policy minus ridge personalization at 2,907 seconds, reported with its interval; ridge personalization’s Spacetop scores were known when the protocol was written.

### Intersubject correlation reference

For each participant, the reference, whose accuracy is the intersubject correlation, was the mean measured response, on the test runs, of the participants whose mean calibration response formed that participant’s shared readout: the fold-excluded population in HCP, with no relative of the participant, and the out-of-fold participants in Spacetop. It was scored with each cohort’s accuracy metric on the same rows and vertices, and compared with the existing predictions by each cohort’s paired bootstrap and sign-flip test. The spatial map applied to it was the participant’s existing map. The protocol was fixed before any reference score was computed and amended once, before any score, for a code receipt; all contrasts are descriptive.

### Cortical maps

For each participant, method and test run, the per-vertex correlations behind the accuracy were kept as a vector over vertices and averaged over the test runs. Family-equal group maps in the full HCP cohort averaged first within each of 89 family units and then equally across families (174 participants), and Spacetop maps averaged across all 79 participants, so that each map’s mean over vertices equals the cohort mean accuracy. The gain map is ridge personalization’s map minus the shared readout’s, and correlations between maps are descriptive Pearson correlations over the 18,954 vertices. Color scales were matched across cohorts within each quantity (running from zero to the common 99th percentile of ISC across cohorts for overall accuracy and ISC, and symmetric zero-centered at the 99th percentile of absolute gain across cohorts for gain). Lateral and medial hemisphere views for both full cohorts appear in Supplementary Figs. 1 and 4.

### Compute

Supplementary Table 15 lists the compute recorded for each method. The times were measured on different hardware and for different stages, so they are given side by side and not divided. The ridge methods ran on a CPU in one process with at most eight threads: the four shared readouts, one per fold and each used by every participant in that fold, and the 30 personal corrections took 247 seconds of wall-clock time in all, with their test predictions. A spatial map took 456 seconds (median) on one thread among eight parallel workers. Joint fine-tuning took 24 GPU-seconds per model on an NVIDIA H200 GPU, 73 per participant for three seeds, measured from the per-job GPU allocation ledgers, and every model was trained anew on the whole population together with the participant. LP-FT took 74 GPU-seconds per participant on the same GPU type for all four amounts, measured by timers inside the jobs that exclude job start-up and data staging. The Spacetop phase of the fine-tuning confirmation took 14,783 GPU-seconds in its 158 participant-amount cells, by the same kind of timers. None of these times includes feature extraction, which all methods share, or the recording and preprocessing of the population’s data, which the shared readout, joint fine-tuning and LP-FT’s initial readout all require.

### Prespecification and data handling

Each adaptation analysis had a protocol committed before its results were scored, except the summary of the shared readout’s gain over zero-shot prediction, which was computed afterwards from stored scores and is reported as descriptive. Predictions or fitted records were hashed, and the hashes committed, before scoring. The GPU cluster that trained the fine-tuned models received calibration responses only. Participant-level data, predictions and identifiers stayed on authorized hosts, all scoring ran on the authorized host, and only aggregates were exported.

## Data availability

HCP data, including the seven-tesla movie-watching data, are available from the WU-Minn HCP Young Adult S1200 release through ConnectomeDB (https://db.humanconnectome.org) under its data-use terms; the pedigree variables require a separate Restricted Data Use agreement. Spacetop raw data are available from OpenNeuro as ds005256 version 1.1.0 and its fMRIPrep derivatives as ds007070 version 1.0.3, under CC0. Participant-level imaging measurements, predictions, family information and stimulus files are not redistributed. The frozen facebook/tribev2 checkpoint is the one released by its authors [7]. Every numerical result reported here is released as an aggregate-only file of means, bootstrap intervals, distributional summaries and counts, with no participant-level value or identifier.

## Code availability

The analysis and method code is released under the MIT license and the participant-free aggregate results under CC BY 4.0 on GitHub: https://github.com/raphaelhauser/calibrating-brain-fm. The version used for this article (v1.0.0) is archived on Zenodo at https://doi.org/10.5281/zenodo.25016476. The release contains the aggregates behind every reported number, the scripts that regenerate every figure and results table from them, tests verifying the released aggregates and reference implementations of the adaptation and specificity methods. Fitting the methods requires the HCP and Spacetop data and the TRIBE v2 checkpoint, which are not redistributed. Imaging preprocessing and TRIBE v2 feature extraction are described in Methods and are not part of the release.

## Acknowledgements

We thank the Human Connectome Project and Spacetop participants and investigators. Data were provided in part by the Human Connectome Project, WU-Minn Consortium (Principal Investigators: David Van Essen and Kamil Ugurbil; 1U54MH091657), funded by the 16 NIH Institutes and Centers that support the NIH Blueprint for Neuroscience Research; and by the McDonnell Center for Systems Neuroscience at Washington University.

M.S. was supported by the National Institute of Mental Health (R01 MH127608) and a Stanford Maternal and Child Health Research Institute (MCHRI) Faculty Scholar Award. E.K. was supported by the DAAD programme Konrad Zuse Schools of Excellence in Artificial Intelligence, sponsored by the German Federal Ministry of Research, Technology and Space.

## Author contributions

R.H. designed and performed the analyses and drafted the manuscript. E.K. contributed to the study design, fine-tuning framing and interpretation. Y.-E.L. contributed to the study design and interpretation. M.S. supervised the work. All authors reviewed and revised the manuscript.

