## Supplementary Information for "Calibrating a brain foundation model to individual viewers"

[1]School of Computation, Information and Technology, Technical University of Munich, Munich, Germany
[2]Department of Psychiatry and Behavioral Sciences, Stanford University, Stanford, CA, USA
[3]Konrad Zuse School of Excellence in Reliable AI (relAI), Munich, Germany
[4]Munich Center for Machine Learning (MCML), Munich, Germany
[*]Correspondence: raphael.hauser@tum.de; saggar@stanford.edu


#### Supplementary Note 1 Results by test run and secondary contrasts of the replication

Each test run contains different movies from the calibration runs and from the other test run. Supplementary Table 2 gives the secondary contrasts of the Spacetop replication.

Supplementary Table 1: **Paired differences in held-out accuracy by test run.** Mean over the 30 participants with 95% bootstrap intervals. Accuracy is the vertex-averaged correlation between predicted and measured responses. Prespecified primary contrasts: the ridge correction minus the shared readout (the confirmation), spatial personalization minus ridge personalization, joint fine-tuning minus ridge personalization, and ridge personalization on TRIBE v2 features minus the same on the input features of the main text's baseline. The shared readout minus zero-shot is descriptive and the other rows are secondary.

| Paired difference | MOVIE3 | MOVIE4 | Both runs |
|---|---|---|---|
| Shared readout minus zero-shot | +0.0063 (0.0025 to 0.0100) | +0.0093 (0.0055 to 0.0131) | +0.0078 (0.0051 to 0.0105) |
| Ridge correction minus shared readout | +0.0064 (0.0042 to 0.0088) | +0.0094 (0.0065 to 0.0125) | +0.0079 (0.0055 to 0.0103) |
| Spatial alignment minus shared readout | +0.0066 (0.0048 to 0.0084) | +0.0113 (0.0091 to 0.0134) | +0.0090 (0.0073 to 0.0105) |
| Spatial alignment minus ridge correction | +0.0002 (−0.0012 to 0.0017) | +0.0019 (−0.0002 to 0.0041) | +0.0011 (−0.0005 to 0.0026) |
| Joint fine-tuning minus shared readout | −0.0011 (−0.0034 to 0.0012) | −0.0038 (−0.0057 to −0.0019) | −0.0024 (−0.0042 to −0.0007) |
| Joint fine-tuning minus ridge personalization | −0.0075 (−0.0109 to −0.0043) | −0.0132 (−0.0167 to −0.0097) | −0.0104 (−0.0133 to −0.0074) |
| Ridge personalization, TRIBE v2 minus input features | +0.0541 (0.0475 to 0.0610) | +0.0492 (0.0422 to 0.0561) | +0.0517 (0.0455 to 0.0577) |

Supplementary Table 2: **Secondary contrasts of the Spacetop replication.** Paired differences in held-out accuracy over the five test runs in the 79 participants, with 1,418 seconds of calibration data and confound-regressed targets unless the row says otherwise, with 95% participant-bootstrap intervals, two-sided sign-flip $p$ values (10,000 draws each) and the number of participants above zero. The first row is the primary contrast; the others are descriptive.

| Contrast | Difference (95% CI) | $p$ | Above zero |
| --- | --- | --- | --- |
| Correction minus shared readout (primary) | +0.0061 (0.0052 to 0.0070) | 0.0001 | 77 of 79 |
| Own minus another participant's correction | +0.0086 (0.0076 to 0.0096) | 0.0001 | 79 of 79 |
| Another participant's correction minus shared readout | −0.0025 (−0.0028 to −0.0022) | 0.0001 | 1 of 79 |
| Correction minus shared readout, without confound regression | +0.0086 (0.0064 to 0.0105) | 0.0001 | 74 of 79 |
| Correction minus shared readout, first test session | +0.0072 (0.0062 to 0.0083) | 0.0001 | 77 of 79 |
| Correction minus shared readout, second test session | +0.0044 (0.0032 to 0.0056) | 0.0001 | 72 of 79 |
| Correction minus shared readout, all 2,907 calibration seconds | +0.0112 (0.0100 to 0.0123) | 0.0001 | 79 of 79 |
| Shared readout minus zero-shot | +0.0109 (0.0093 to 0.0123) | 0.0001 | 75 of 79 |

#### Supplementary Note 2 Full-cohort HCP evaluation

The 30 confirmation representatives and 17 reserve representatives together cover all 47 eligible family units, which contain 92 participants (Supplementary Table 3). The remaining 42 family units contain 82 participants: 60 whose personal-calibration or rest-alignment outcomes had been examined previously, and 22 of their relatives. All 174 participants had contributed to population training and earlier cohort-wide parcel analyses. The 0.0077 and 0.0050 mean gains describe these two family groups, and their difference has no established explanation. All 17 reserve representatives improved on the shared readout (+0.0079), and they enter the 47-, 92- and 174-participant summaries as overlapping extensions rather than independent replications.

Supplementary Table 4 compares the family-equal primary estimates across the 89 family units with participant-equal sensitivity estimates and lists the full-cohort gains in MOVIE3 and MOVIE4 separately. Supplementary Fig. 1 shows the full four-view family-equal vertex maps across all 89 families on the cohort-matched display scales of Fig. 4. The family-mean personal gain was positive at 94.1% of the 18,954 valid vertices. Across vertices, ridge personalization's accuracy correlated 0.938 with the intersubject correlation, and the personal gain correlated 0.330 with it. Between the overlapping full-cohort and 30-participant samples, the gain maps correlated 0.827 and the intersubject correlation maps 0.996.

Supplementary Table 3: **HCP cohort accounting and personal ridge correction gain.** Family-equal mean gain of the personal ridge correction over the shared readout on MOVIE3 and MOVIE4 with 95% family-bootstrap intervals and the counts of participants and family units above zero.

| Evaluation group | Participants / families | Family-equal gain (95% CI) | Positive (part. / fam.) |
| --- | --- | --- | --- |
| Original confirmation representatives | 30 / 30 | +0.0079 (0.0055 to 0.0103) | 30 of 30 / 30 of 30 |
| Reserve representatives | 17 / 17 | +0.0079 (0.0057 to 0.0101) | 17 of 17 / 17 of 17 |
| All eligible representatives | 47 / 47 | +0.0079 (0.0062 to 0.0096) | 47 of 47 / 47 of 47 |
| All members of eligible families | 92 / 47 | +0.0077 (0.0061 to 0.0092) | 90 of 92 / 46 of 47 |
| All members of previously examined families | 82 / 42 | +0.0050 (0.0039 to 0.0062) | 79 of 82 / 42 of 42 |
| Full HCP cohort | 174 / 89 | +0.0064 (0.0054 to 0.0075) | 169 of 174 / 88 of 89 |

Supplementary Table 4: **Full-cohort HCP levels, contrasts and weighting sensitivity.** Family-equal estimates across all 89 family units alongside participant-equal sensitivity estimates with family-cluster bootstrap intervals across all 174 participants (shared readout plus personal ridge correction is ridge personalization).

| Quantity | Family-equal (95% CI) | Participant-equal (95% CI) | Positive (part. / fam.) |
| --- | --- | --- | --- |
| *Accuracy levels, held-out runs* | | | |
| Zero-shot prediction | 0.0977 (0.0934 to 0.1017) | 0.0973 (0.0930 to 0.1016) | – |
| Shared readout | 0.1084 (0.1039 to 0.1127) | 0.1079 (0.1032 to 0.1122) | – |
| Ridge personalization | 0.1148 (0.1098 to 0.1197) | 0.1143 (0.1091 to 0.1193) | – |
| Another nonrelative’s correction | 0.1063 (0.1020 to 0.1105) | 0.1058 (0.1012 to 0.1101) | – |
| Intersubject correlation reference | 0.2055 (0.1974 to 0.2132) | 0.2041 (0.1955 to 0.2125) | – |
| *Paired contrasts, held-out runs* | | | |
| Ridge personalization minus shared readout | +0.00642 (0.00535 to 0.00747) | +0.00640 (0.00535 to 0.00746) | 169 of 174 / 88 of 89 |
| Shared readout minus zero-shot | +0.0107 (0.0095 to 0.0119) | +0.0106 (0.0094 to 0.0118) | 157 of 174 / 86 of 89 |
| Own minus another nonrelative’s correction | +0.0085 (0.0073 to 0.0097) | +0.0084 (0.0073 to 0.0096) | 170 of 174 / 88 of 89 |
| Another nonrelative’s correction minus shared readout | −0.0021 (−0.0024 to −0.0018) | −0.0020 (−0.0023 to −0.0018) | 5 of 174 / 0 of 89 |
| Reference minus ridge personalization | +0.0907 (0.0867 to 0.0945) | +0.0899 (0.0858 to 0.0939) | 172 of 174 / 89 of 89 |
| *By test run, ridge correction minus shared readout* | | | |
| MOVIE3, ridge correction minus shared readout | +0.00547 (0.00446 to 0.00651) | +0.00542 (0.00437 to 0.00644) | 157 of 174 / 84 of 89 |
| MOVIE4, ridge correction minus shared readout | +0.00736 (0.00615 to 0.00860) | +0.00739 (0.00619 to 0.00862) | 167 of 174 / 88 of 89 |

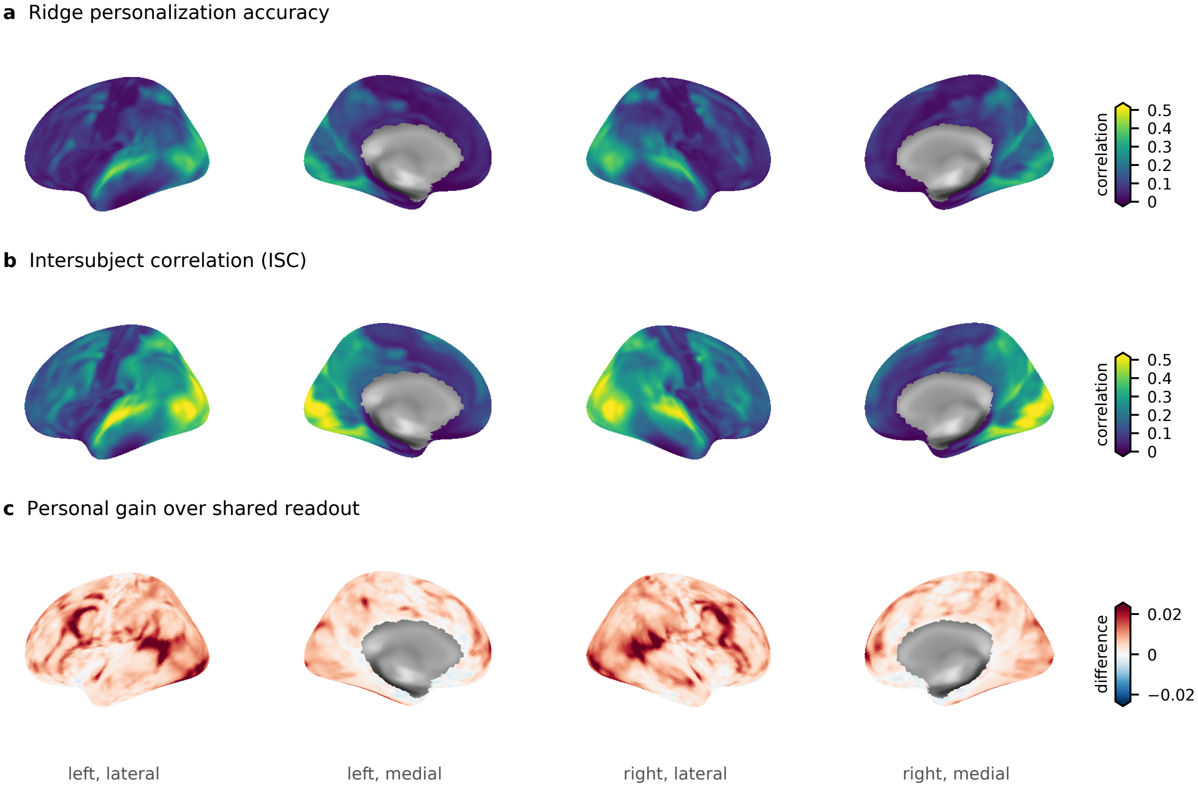


Supplementary Fig. 1: **Cortical maps across the full HCP cohort (four views).** Family-equal group means across all 89 HCP family units (174 participants) at each of the 18,954 valid vertices, plotted on the cohort-matched display scales of Fig. 4 of the main text: (a) held-out accuracy of ridge personalization, (b) the intersubject correlation, (c) the personal gain over the shared readout.

### Supplementary Note 3 Calibration amounts and full-cohort extensions

Two follow-up protocols on the 30 HCP confirmation participants refitted ridge personalization and spatial personalization at four nested amounts of calibration data and added the individual FIR model and ridge personalization + LP-FT (Methods). Supplementary Table 5 lists their five primary contrasts with the Holm adjustment over all five, Supplementary Table 6 lists the accuracy and paired differences at each amount and Supplementary Fig. 2 plots these 30-participant curves including the individual FIR model. Full-cohort ridge learning curves (174 HCP and 79 Spacetop participants) and full-cohort 1,418-s spatial personalization comparisons appear in Fig. 3 of the main text and Supplementary Tables 7 and 8. The contrast on a second encoder, the MIRAGE representation [1], was not run: its stored features did not pass the protocol's check of alignment with the stimulus, no feature was re-extracted, and the contrast entered the Holm correction with $p = 1$.

The penalty of the personal correction was at the top of its grid, which keeps the correction close to zero, for 9 of the 30 participants at 91 seconds, 7 at 356, 11 at 710 and 3 at 1,418 seconds. The FIR model's vertexwise penalties were often at an edge of the grid, which was not extended: on average 29% of vertices at the lower edge and 31% at the upper edge at 91 seconds, and 15% and 19% at 1,418 seconds.

Supplementary Table 5: **Primary contrasts of the calibration-amount follow-ups.** Areas are normalized trapezoidal areas of a participant's difference curve over the logarithm of the amount, 91 to 1,418 labeled seconds; the last row compares two amounts. Means over the 30 participants with 95% bootstrap intervals, by test run descriptively, two-sided sign-flip $p$, Holm-adjusted $p$ over the five contrasts and the number of participants above zero. A contrast is resolved when its Holm-adjusted $p$ is below 0.05 and its interval excludes zero on the same side. The second encoder is MIRAGE [1].

| Primary contrast | Both test runs (95% CI) | MOVIE3 | MOVIE4 | $p$ | Holm $p$ | Above zero | Reading |
| --- | --- | --- | --- | --- | --- | --- | --- |
| Ridge correction minus shared readout, area | +0.0023 (0.0010 to 0.0035) | +0.0015 (0.0004 to 0.0025) | +0.0030 (0.0013 to 0.0050) | 0.0021 | 0.0063 | 25 of 30 | correction higher |
| Ridge personalization minus individual FIR model, area | +0.0731 (0.0671 to 0.0787) | +0.0710 (0.0649 to 0.0768) | +0.0752 (0.0679 to 0.0823) | 0.0001 | 0.0005 | 30 of 30 | ridge personalization higher |
| Ridge correction on a second encoder, area | not run | – | – | 1 | 1 | – | not run |
| Ridge personalization minus LP-FT, area | +0.00044 (0.00009 to 0.00083) | +0.00065 (0.00015 to 0.00120) | +0.00024 (−0.00014 to 0.00064) | 0.0259 | 0.0518 | 16 of 30 | not resolved |
| Ridge personalization at 356 s minus LP-FT at 1,418 s | −0.0062 (−0.0088 to −0.0038) | – | – | 0.0001 | 0.0005 | 6 of 30 | LP-FT at 1,418 s higher |

Supplementary Table 6: **Accuracy and paired differences at each calibration amount (30 HCP confirmation participants).** Means over the 30 participants. The shared readout (0.1059) and the zero-shot prediction (0.0981) are the same at every amount. Differences carry pointwise 95% bootstrap intervals and are followed by the number of participants above zero; for ridge personalization minus LP-FT, the 13, 11, 12 and 9 participants whose validation kept step 0 have a difference of exactly zero, and the simultaneous 95% band covers the four amounts together.

| Labeled calibration seconds | 91 | 356 | 710 | 1,418 |
|---|---|---|---|---|
| *Held-out accuracy* | | | | |
| Ridge personalization | 0.1046 | 0.1075 | 0.1098 | 0.1138 |
| Ridge personalization + LP-FT | 0.1037 | 0.1070 | 0.1097 | 0.1137 |
| Spatial personalization | 0.0855 | 0.1022 | 0.1094 | 0.1148 |
| Individual FIR model | 0.0221 | 0.0336 | 0.0411 | 0.0527 |
| Individual single-delay model | 0.0181 | 0.0278 | 0.0351 | 0.0444 |
| *Paired difference, mean (pointwise 95% CI); participants above zero* | | | | |
| Ridge personalization minus shared readout | −0.0013 (−0.0029 to 0.0002); 18 | +0.0016 (−0.0005 to 0.0034); 24 | +0.0039 (0.0023 to 0.0056); 29 | +0.0079 (0.0055 to 0.0103); 30 |
| Spatial personalization minus shared readout | −0.0203 (−0.0242 to −0.0169); 0 | −0.0037 (−0.0068 to −0.0009); 11 | +0.0036 (0.0011 to 0.0058); 21 | +0.0090 (0.0072 to 0.0105); 28 |
| Ridge personalization minus LP-FT | +0.00087 (0.00014 to 0.00177); 13 | +0.00049 (−0.00019 to 0.00134); 10 | +0.00011 (−0.00023 to 0.00051); 7 | +0.00011 (−0.00009 to 0.00034); 13 |
| simultaneous 95% band | (−0.00018 to 0.00193) | (−0.00050 to 0.00149) | (−0.00037 to 0.00059) | (−0.00016 to 0.00039) |
| Ridge personalization minus FIR model | +0.0825 (0.0761 to 0.0888); 30 | +0.0739 (0.0674 to 0.0800); 30 | +0.0686 (0.0629 to 0.0742); 30 | +0.0611 (0.0554 to 0.0666); 30 |
| FIR model minus zero-shot | −0.0760 (−0.0827 to −0.0693); 0 | −0.0645 (−0.0709 to −0.0579); 0 | −0.0569 (−0.0626 to −0.0514); 0 | −0.0454 (−0.0505 to −0.0403); 0 |
| FIR model minus single-delay model | +0.0040 (0.0028 to 0.0051); 26 | +0.0058 (0.0047 to 0.0068); 29 | +0.0060 (0.0050 to 0.0071); 29 | +0.0083 (0.0070 to 0.0096); 30 |

Supplementary Table 7: **Full-cohort ridge personalization learning curves.** Held-out accuracy and gain over the shared readout across nested calibration budgets in the full HCP cohort (174 participants across 89 family units, family-equal mean) and Spacetop (79 participants, confound-regressed primary targets), plotted in Fig. 3a,b. Pointwise 95% bootstrap intervals and two-sided sign-flip $p$ values use 10,000 family (HCP) or participant (Spacetop) draws; top penalty counts participants selecting $10^{10}$. Note that the 1,418-s HCP point estimate (+0.0064) reproduces Supplementary Table 4 identically, while its upper bootstrap bound rounds to 0.0074 versus 0.0075 due to independent bootstrap draws.

| Cohort and budget | Accuracy (95% CI) | Gain vs. shared (95% CI) | $p$ | Positive | Top penalty |
|---|---|---|---|---|---|
| *HCP 7T, 174 participants across 89 families (family-equal)* | | | | | |
| 91 s | 0.1043 (0.0995 to 0.1091) | −0.0041 (−0.0058 to −0.0025) | 0.0001 | 96 / 38 fam. | 51 of 174 |
| 356 s | 0.1089 (0.1041 to 0.1135) | +0.0005 (−0.0009 to 0.0016) | 0.4955 | 147 / 71 fam. | 52 of 174 |
| 710 s | 0.1118 (0.1069 to 0.1166) | +0.0034 (0.0025 to 0.0043) | 0.0001 | 161 / 81 fam. | 37 of 174 |
| 1,418 s | 0.1148 (0.1098 to 0.1196) | +0.0064 (0.0054 to 0.0074) | 0.0001 | 169 / 88 fam. | 19 of 174 |
| Log-budget area (91–1,418 s) | – | +0.0008 (−0.0002 to 0.0017) | 0.1019 | 123 / 61 fam. | – |
| *Spacetop 3T, 79 participants (confound-regressed primary targets)* | | | | | |
| 91 s | 0.0705 (0.0661 to 0.0749) | −0.0055 (−0.0079 to −0.0032) | 0.0001 | 39 of 79 | 20 of 79 |
| 356 s | 0.0755 (0.0712 to 0.0795) | −0.0005 (−0.0016 to 0.0005) | 0.3587 | 62 of 79 | 26 of 79 |
| 710 s | 0.0784 (0.0740 to 0.0825) | +0.0024 (0.0012 to 0.0034) | 0.0001 | 73 of 79 | 6 of 79 |
| 1,418 s | 0.0821 (0.0775 to 0.0864) | +0.0061 (0.0052 to 0.0070) | 0.0001 | 77 of 79 | 1 of 79 |
| Log-budget area (91–1,418 s) | – | −0.0002 (−0.0011 to 0.0007) | 0.7054 | 52 of 79 | – |
| Secondary 2,907 s | 0.0872 (0.0824 to 0.0917) | +0.0112 (0.0101 to 0.0123) | 0.0001 | 79 of 79 | 1 of 79 |

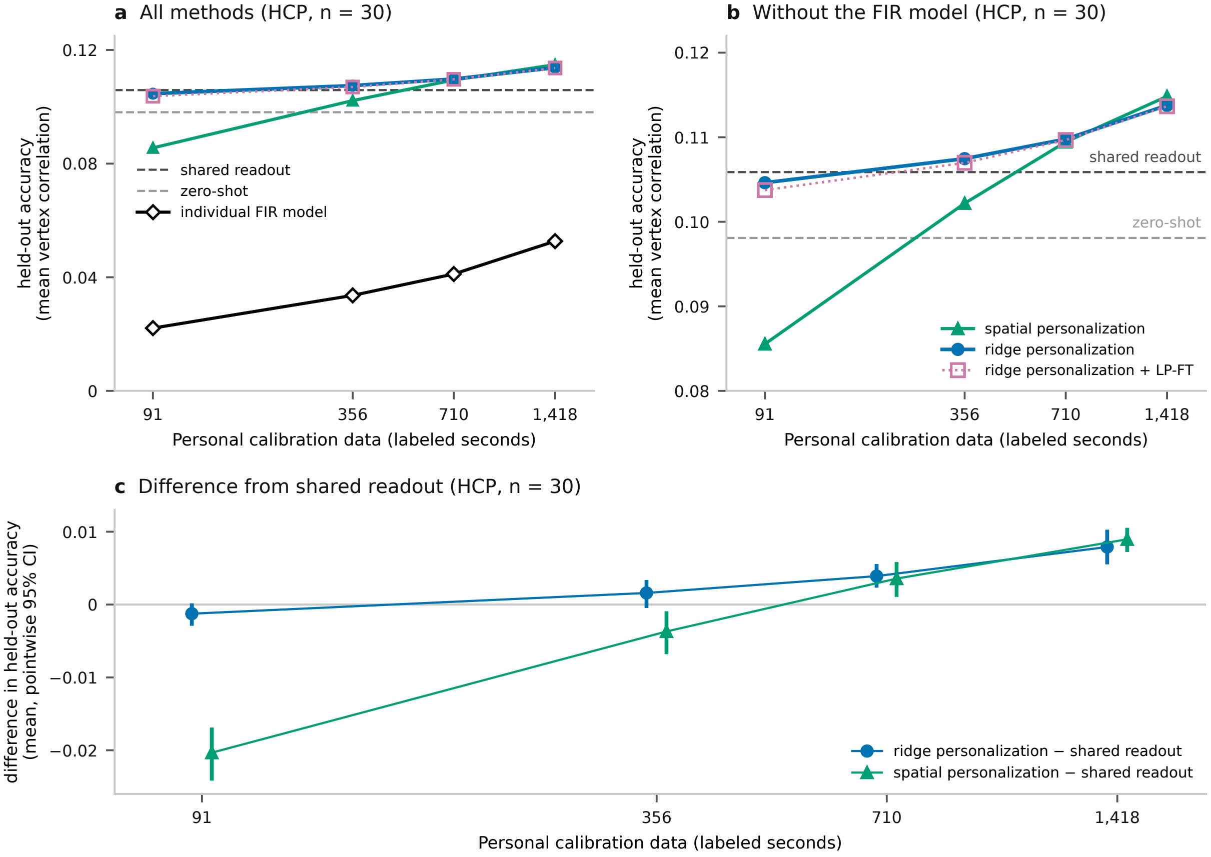


Supplementary Fig. 2: **Calibration-amount curves including the individual FIR model (30 HCP confirmation participants).** Ridge personalization, spatial personalization and ridge personalization + LP-FT were refitted with 91, 356, 710 and 1,418 labeled seconds of each participant's two calibration runs; the shared readout and zero-shot prediction (dashed) use none of the participant's data. (a) All methods on one scale including the individual FIR model fitted to the participant alone. (b) Without the FIR model on a narrower scale. (c) Paired differences from the shared readout with pointwise 95% intervals (values in Supplementary Table 6).

Supplementary Table 8: **Full-cohort spatial personalization at 1,418 s.** Family-equal estimates across all 89 HCP family units (with participant-equal sensitivity on the right, “pe”) and participant-equal estimates across 79 Spacetop participants (confound-regressed primary targets), with 95% bootstrap intervals and two-sided sign-flip $p$ values (10,000 draws). Adjacent-vertex similarity reports mean Pearson correlation between neighboring valid vertices for shared readout (S), ridge personalization and spatial personalization (masking edges incident to constant target vertices in Spacetop).

| Cohort and quantity (1,418 s) | Primary estimate (95% CI) | $p$ or sensitivity | Positive |
| --- | --- | --- | --- |
| *HCP 7T, 174 participants across 89 families (family-equal primary; participant-equal right)* | | | |
| Spatial personalization level | 0.1153 (0.1102 to 0.1203) | 0.1147 (0.1094 to 0.1199) | – |
| Another nonrelative’s spatial map | 0.0916 (0.0878 to 0.0951) | 0.0911 (0.0873 to 0.0948) | – |
| Spatial minus shared readout | +0.0069 (0.0058 to 0.0080) | $p = 0.0001$, pe +0.0068 (0.0056 to 0.0079) | 159 / 82 fam. |
| Spatial minus ridge personalization | +0.0005 (−0.0005 to 0.0015) | $p = 0.3325$, pe +0.0004 (−0.0005 to 0.0014) | 90 / 53 fam. |
| Own minus another nonrelative’s map | +0.0238 (0.0221 to 0.0254) | $p = 0.0001$, pe +0.0236 (0.0218 to 0.0253) | 170 / 89 fam. |
| Another’s spatial map minus shared | −0.0168 (−0.0176 to −0.0160) | $p = 0.0001$, pe −0.0168 (−0.0176 to −0.0159) | 0 / 0 fam. |
| Own minus another’s ridge correction | +0.0085 (0.0074 to 0.0096) | $p = 0.0001$, pe +0.0084 (0.0073 to 0.0097) | 170 / 88 fam. |
| MOVIE3, spatial minus ridge | −0.0004 (−0.0014 to 0.0005) | $p = 0.3893$, pe −0.0005 (−0.0014 to 0.0004) | 87 / 40 fam. |
| MOVIE4, spatial minus ridge | +0.0014 (0.0002 to 0.0026) | $p = 0.0241$, pe +0.0013 (0.0001 to 0.0025) | 100 / 57 fam. |
| Adjacent-vertex similarity (S / Ridge / Spatial) | 0.9425 / 0.9205 / 0.7871 | – | – |
| *Spacetop 3T, 79 participants (confound-regressed primary targets)* | | | |
| Spatial personalization level | 0.0820 (0.0775 to 0.0863) | $p = 0.0001$ | – |
| Another participant’s spatial map | 0.0624 (0.0591 to 0.0655) | $p = 0.0001$ | – |
| Spatial minus shared readout | +0.0060 (0.0051 to 0.0070) | $p = 0.0001$ | 72 of 79 |
| Spatial minus ridge personalization | −0.0001 (−0.0008 to 0.0007) | $p = 0.8746$ | 36 of 79 |
| Own minus another participant’s map | +0.0196 (0.0181 to 0.0211) | $p = 0.0001$ | 79 of 79 |
| Another’s spatial map minus shared | −0.0136 (−0.0143 to −0.0127) | $p = 0.0001$ | 0 of 79 |
| Own minus another’s ridge correction | +0.0086 (0.0076 to 0.0096) | $p = 0.0001$ | 79 of 79 |
| Adjacent-vertex similarity (S / Ridge / Spatial) | 0.9426 / 0.9146 / 0.7563 | – | – |

### Supplementary Note 4 Participant specificity of compact encoding models

This endpoint asks whether a compact encoding model calibrated to one participant is specific to that participant, with the TRIBE v2 representation and with its input features. Its targets, calibration and models differ from those of the adaptation analyses, and its values are correlation differences on a residual target, so their sizes are not comparable with the full-response accuracies of the main text.

*Endpoint.* In each of four rotations, a low-rank ridge model was calibrated to the participant's stimulus-aligned residual from a group template and tested on the held-out run or session. Specificity was the correlation of the participant's own model with their held-out residual, minus that of an unrelated participant's model from the same fold, chosen by a fixed cyclic assignment.

*HCP.* The 174 participants from 89 family units used the four movie runs, with responses averaged within the Schaefer-1000 cortical parcels [2] and z-scored within run; three runs served for calibration and the fourth for testing. Parcel averages were computed on the fs_LR cortical surface rather than fsaverage5. The group template was the mean response of participants outside the outer fold, with the participant's weighting of it estimated from the calibration runs alone. The model used the leading components of a randomized singular-value decomposition of each feature set; its rank (5 to 1,000) and penalty ($10^0$ to $10^7$) were chosen by leaving one calibration run out, using only the participant's own accuracy, and it was refitted on the three calibration runs. Both feature sets were centered within each retained clip and standardized by their own calibration statistics. Family-equal means, family-bootstrap intervals and family sign-flip tests used 10,000 draws, and the protocol was committed before the results were scored.

*Spacetop.* The 79 participants of the replication [3] were analyzed in the same way, with one session held out in each rotation, participants as the resampling units, responses averaged within the same parcels, and 15 released motion and tissue confound channels regressed out. Confound regression used an expanded nuisance design built from those high-pass filtered channels (their squares, first differences of the tissue signals, clip indicators and an intercept), and calibration was capped at 662 rows per calibration session. Neither feature set was centered within clips, so the two feature sets were processed identically but not by the HCP rule. Neither the TRIBE v2 paper nor its release lists Spacetop among the training datasets.

*Result.* In HCP, specificity was 0.0424 (0.0381 to 0.0469) with the TRIBE v2 representation and 0.0234 (0.0207 to 0.0260) with its input features, a difference of 0.0191 (0.0148 to 0.0232) that was positive in 76 of 89 family units and in each of the four held-out runs (main-text Fig. 5, Supplementary Table 9). In Spacetop it was 0.0350 (0.0313 to 0.0388) against 0.0132 (0.0114 to 0.0150), a difference of 0.0218 (0.0185 to 0.0251) that was positive in 75 of 79 participants and in each of the four held-out sessions. Replacing each TRIBE v2 feature's Fourier phases while keeping its power spectrum reduced HCP specificity at a fixed rank of 50 from 0.0478 to 0.0008 ($-0.0026$ to 0.0040), so the endpoint depends on the timing of the stimulus.

*Limits.* Two HCP analyses that bear on this reading were run before the input features were centered within clips. In the first, the TRIBE v2 representation improved a fixed-rank model over its inputs by a similar factor for the shared group response and for the participant's residual, so the representation makes stimulus-locked signal in general easier to reach, the participant-specific part included. In the second, the advantage was largely retained after measured motion and tissue signals were regressed out of the responses, and the same models also predicted those signals better from TRIBE v2, so the advantage is not established as purely neural. The 30 participants of the adaptation analyses are among the 174 (Methods).

Supplementary Table 9: **Specificity of compact encoding models on the learned representation and on its inputs.** Family-equal means with 95% family-bootstrap intervals in HCP and participant means with 95% participant-bootstrap intervals in Spacetop, and the number of family units or participants with a positive difference. In HCP, both feature sets were centered within each retained clip; in Spacetop, neither was.

| Cohort and encoder | Learned representation | Input features | Difference, units above zero |
| --- | --- | --- | --- |
| HCP, TRIBE v2 | 0.0424 (0.0381 to 0.0469) | 0.0234 (0.0207 to 0.0260) | +0.0191 (0.0148 to 0.0232), 76 of 89 |
| Spacetop, TRIBE v2 | 0.0350 (0.0313 to 0.0388) | 0.0132 (0.0114 to 0.0150) | +0.0218 (0.0185 to 0.0251), 75 of 79 |

#### Supplementary Note 5 Joint fine-tuning reconstruction

The released TRIBE v2 code contains the components of its fine-tuning procedure, but no fine-tuning configuration and no loader for the HCP study. The released configuration records pretraining, and the paper states that fine-tuning uses the hyperparameters described for training. Where the paper's text and the released configuration disagree, on the optimizer, the learning-rate schedule and the batch size, the reconstruction followed the configuration; batches of 16 would have halved the number of optimizer steps in the epoch. Supplementary Table 10 separates the paper, the released code and configuration, and this study.

Each calibration run was cut into eight non-overlapping 100-s windows from run onset, which together cover every retained row, so each participant contributed 16 windows and one epoch took 280 to 284 steps; the loss counted only retained rows and valid vertices. The released resizing code factorizes the product of the low-rank layer and the mean readout at rank 128, keeps one factor as a projection from the transformer's 1,152 dimensions to 128 that all participants share, and copies the other factor and the mean bias to every readout block, including one block used for subject dropout. The original procedure starts the new blocks from the mean of its training participants' readouts; the public checkpoint holds only the readout used for unseen subjects, so the blocks started from that readout. The extractor features were cached once, and prediction used the participant's own block in evaluation mode. The training loop reproduced the released forward pass and loss, and with a single subject it matched the per-participant study's training path step for step.

The paper fine-tunes on half of each participant's data, at most one hour, and its HCP data average about one hour per participant, so its HCP regime is about 30 minutes per participant; the calibration here is 1,418 seconds, about 24 minutes. Fine-tuning changed the encoder's weights outside the readout by a median of 1.3% and each participant's own readout block by a median of 2.3%, as relative changes.

Supplementary Table 10: **Joint fine-tuning: the TRIBE v2 paper, its released code and configuration, and this reconstruction.** Sources in parentheses: sections and tables of the paper [4]; files and lines of the released configuration (snapshot `f894e78`) and code (commit `38b3db0`). A dash marks an element that this study did not take from that source.

| Element | Paper | Released code and configuration | This study |
|---|---|---|---|
| Scope | fine-tuning for one epoch on each subject (2.4), with the subject block retrained for the test subjects (5.4), which we read as one model per study | no fine-tuning configuration released | one model per evaluation participant and seed, on that participant's population and the participant |
| Trained parameters | all parameters unfrozen (5.4); feature extractors frozen (5.1, 5.2) | `freeze_backbone` false (`main.py` 312, 435) | every parameter after the frozen extractors |
| Readout blocks | averaged readout factorized at rank 128 into a shared layer and a new subject block (5.4) | rank-128 decomposition of the low-rank layer times the mean readout; one block per subject plus one for subject dropout (`main.py` 421–467) | the released code; blocks started from the readout for unseen subjects, the only one the checkpoint holds |
| Optimizer | AdamW (training settings, applied to fine-tuning in 5.4) | Adam, learning rate $10^{-4}$, no weight decay (`config.yaml` 561–566) | as the configuration |
| Schedule | linear warm-up to $10^{-4}$ over the first 10% of steps, then cosine decay | one-cycle, maximum $10^{-4}$, 10% warm-up, stepped every step (`config.yaml` 567–572) | as the configuration |
| Batch | 16 | 8 windows of 100 s (`config.yaml` 497–500) | as the configuration; one epoch of 280 to 284 steps |
| Regularization | – | modality dropout 0.3, subject dropout 0.1, no other dropout (`config.yaml` 514–553) | as the configuration |
| Loss and precision | – | mean squared error; 32-bit by default | the same, over retained rows and valid vertices |
| Selection | one epoch | no early stopping unless a patience is set (`main.py` 540) | none |
| Calibration data | half of each participant's data, at most one hour (2.4, 5.4); about one hour per HCP participant (Table 1) | split by run with a fixed seed (`eventstransforms.py`) | MOVIE1 and MOVIE2 (1,418 s) |
| Targets | volumetric data projected to fsaverage5 | ball projection of 3-mm radius (`config.yaml` 142–148) | surface data resampled to fsaverage5 |
| HCP study loader | – | not released | reconstructed |
| Training loop | – | Lightning module | reimplemented with the released modules |

#### Supplementary Note 6 Fine-tuning from ridge personalization (LP-FT)

*Selection.* For each participant and amount, validation compared 13 candidates: step 0, and 1, 2, 4, 8, 16 or 32 optimizer steps at encoder learning rates of $10^{-6}$ and $10^{-5}$ (Methods). Validation kept step 0, ridge personalization, for 13, 11, 12 and 9 of the 30 participants at 91, 356, 710 and 1,418 seconds, 45 of the 120 participant-amount pairs (Supplementary Table 11). Most other selections used the larger learning rate, and up to 7 of 30 selected the last checkpoint, 32 steps. Averaged over participants and the two inner folds, validation accuracy moved by at most 0.0002 with the smaller rate, and with the larger rate it fell by 0.0014 to 0.0034 at 32 steps, most of it beyond eight steps (Supplementary Fig. 3).

*Refits.* At the refit, the median relative change of the encoder weights, the norm of the change divided by the norm of the released weights, was 0.041%, 0.039%, 0.034% and 0.034% at the four amounts, over the 51, 57, 54 and 63 refits, three seeds for each participant for whom a later step was selected. The median relative change of the readout from its initialization was 0.061%, 0.060%, 0.087% and 0.088%. The standard deviation of accuracy over the three seeds averaged 0.00006 in the 75 participant-amount pairs with a refit and was zero in the other 45.

*Differences at each amount.* Ridge personalization minus LP-FT was 0.00087 at 91 seconds, 0.00049 at 356, 0.00011 at 710 and 0.00011 at 1,418 seconds (Supplementary Table 6). Its pointwise interval excluded zero at 91 seconds only, and the simultaneous 95% band included zero at every amount, so no difference at a single amount and no crossover was resolved. By test run, the area difference was 0.00065 (0.00015 to 0.00120) in MOVIE3 and 0.00024 ($-0.00014$ to 0.00064) in MOVIE4. LP-FT at 1,418 seconds exceeded ridge personalization at 356 seconds by about as much as ridge personalization itself gained between these amounts, 0.0063.

*Verification.* The largest relative difference between a returned test-run prediction at step 0 and ridge personalization was $6.5 \times 10^{-7}$. The run used 705 optimizer trajectories and 18,531 steps, within the protocol's bounds of 840 and 26,880, on NVIDIA H200 GPUs.

Supplementary Table 11: **Ridge personalization + LP-FT: selected settings and refits.** Counts of the 30 participants at each amount. The larger and smaller encoder learning rates are $10^{-5}$ and $10^{-6}$, with readout rates of one tenth of them. Inner-fold penalties are those of the corrections that initialized the validation trajectories, at either edge of the grid from $10^{0}$ to $10^{10}$. Relative changes are the norm of the change in the encoder or readout weights divided by the norm of their starting values, medians over the refits.

| Labeled calibration seconds | 91 | 356 | 710 | 1,418 |
| --- | ---: | ---: | ---: | ---: |
| Validation kept step 0, the frozen solution | 13 | 11 | 12 | 9 |
| Selected 1, 2 or 4 steps | 6 | 8 | 5 | 6 |
| Selected 8 or 16 steps | 4 | 4 | 10 | 12 |
| Selected 32 steps, the last checkpoint | 7 | 7 | 3 | 3 |
| Selected the larger encoder learning rate | 15 | 19 | 16 | 18 |
| Selected the smaller encoder learning rate | 2 | 0 | 2 | 3 |
| Inner-fold correction penalty at a grid edge, training on MOVIE1 | 10 | 1 | 3 | 3 |
| Inner-fold correction penalty at a grid edge, training on MOVIE2 | 4 | 2 | 2 | 6 |
| Refits: participants with a refit, three seeds each | 51 | 57 | 54 | 63 |
| Median relative change of the encoder weights at the refit (%) | 0.041 | 0.039 | 0.034 | 0.034 |
| Median relative change of the readout weights at the refit (%) | 0.061 | 0.060 | 0.087 | 0.088 |

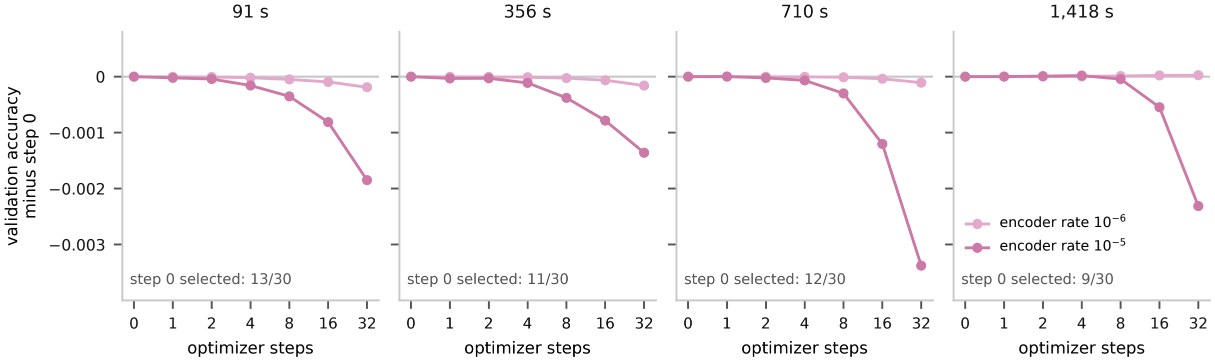


Supplementary Fig. 3: **Ridge personalization + LP-FT validation accuracy by optimizer step.** At each amount, the change from step 0 in validation accuracy, averaged over participants and over the two inner folds, at the two encoder learning rates; step 0 is ridge personalization. Steps are evenly spaced, not to scale. Each panel gives the number of participants for whom validation kept step 0.

#### Supplementary Note 7 Fine-tuning confirmation

*Development.* Supplementary Table 12 gives each recipe's score in the 30 HCP participants. The score, a mean of each participant's best step, rose with the learning rate within each arm, and the selected recipe, adapters of rank 8 at a rate of $3 \times 10^{-3}$, was at the largest rate of the grid, which was not extended. Because it takes each participant's best step, the score favors recipes that move quickly. On the mean validation curves, every recipe gained between 0.0004 and 0.0010 over ridge personalization at its best step, and the selected recipe gained about as much as the full encoder at $3 \times 10^{-5}$. Its mean validation accuracy over both inner folds was highest at step 4 and fell with more steps, while its training loss kept falling, so longer training fitted the calibration runs more closely and predicted the other run less well.

*Test.* At 2,907 seconds, the selected steps were 0 for 11 participants, 1 for 8, 2 for 5, 4 for 16, 8 for 12, 16 for 20, 32 for 2 and 64 for 5; no participant reached step 512. The refitted predictions differed from ridge personalization by a median of 45% of their norm, so the comparison is between clearly different predictions. Supplementary Table 13 gives every contrast. The difference between the primary policy and training the readout alone compares two policies selected on separate trajectories; it is not a share of the effect that belongs to the encoder.

Supplementary Table 12: **Fine-tuning confirmation: development recipes in HCP.** Mean over the 30 participants of the best mean validation accuracy over the two inner folds, at a common step per participant, with and without step 0, and the number of participants whose best step was 0. Validation used only the calibration runs. Readout rates were one tenth of the listed encoder or adapter rate. Taking each participant's best step makes these scores optimistic: the selected recipe's mean validation curve peaked 0.0010 above ridge personalization, at step 4.

| Recipe | Score, steps 1–512 | Score, steps 0–512 | Participants at step 0 |
| --- | ---: | ---: | ---: |
| Full encoder, rate 1e-6 | 0.10685 | 0.10685 | 3 |
| Full encoder, rate 1e-5 | 0.10705 | 0.10706 | 4 |
| Full encoder, rate 3e-5 | 0.10718 | 0.10720 | 5 |
| Full encoder, rate 1e-4 | 0.10732 | 0.10740 | 6 |
| Adapters, rank 8, rate 1e-5 | 0.10670 | 0.10670 | 8 |
| Adapters, rank 8, rate 1e-4 | 0.10694 | 0.10694 | 8 |
| Adapters, rank 8, rate 1e-3 | 0.10725 | 0.10727 | 8 |
| Adapters, rank 8, rate 3e-3 | 0.10753 | 0.10758 | 9 |
| Adapters, rank 32, rate 1e-5 | 0.10641 | 0.10641 | 7 |
| Adapters, rank 32, rate 1e-4 | 0.10666 | 0.10666 | 8 |
| Adapters, rank 32, rate 1e-3 | 0.10703 | 0.10705 | 9 |
| Adapters, rank 32, rate 3e-3 | 0.10743 | 0.10750 | 9 |
| Ridge personalization (step 0) | 0.10542 | | |

Supplementary Table 13: **Fine-tuning confirmation in Spacetop (ridge personalization + LoRA).** Paired differences in held-out accuracy over the five test runs in the 79 participants, with 95% participant-bootstrap intervals and two-sided sign-flip $p$ values (10,000 draws each), and the number of participants above zero. The primary policy chooses its number of steps, including none, by validation; the best positive step requires at least one update; the readout-alone control trains only the readout with the same schedule.

| Contrast | Difference (95% CI) | $p$ | Above zero |
| --- | --- | ---: | ---: |
| Primary policy minus ridge personalization (primary), 2,907 s | −0.0013 (−0.0025 to −0.0003) | 0.0141 | 23 of 79 |
| Best positive step minus ridge personalization, 2,907 s | −0.0013 (−0.0025 to −0.0003) | 0.0185 | 30 of 79 |
| Readout alone minus ridge personalization, 2,907 s | −0.0006 (−0.0009 to −0.0003) | 0.0001 | 23 of 79 |
| Primary policy minus readout alone, 2,907 s | −0.0008 (−0.0019 to 0.0002) | 0.1747 | 43 of 79 |
| Primary policy minus ridge personalization, 1,418 s | −0.0013 (−0.0024 to −0.0004) | 0.0052 | 31 of 79 |
| Best positive step minus ridge personalization, 1,418 s | −0.0013 (−0.0024 to −0.0004) | 0.0072 | 37 of 79 |
| Readout alone minus ridge personalization, 1,418 s | +0.0000 (−0.0004 to 0.0005) | 0.9260 | 38 of 79 |

### Supplementary Note 8 Cortical maps in Spacetop

Supplementary Fig. 4 shows all four hemisphere views for the 79 Spacetop participants with 1,418 seconds of calibration data and confound-regressed targets, complementing the lateral views in Fig. 4 of the main text.

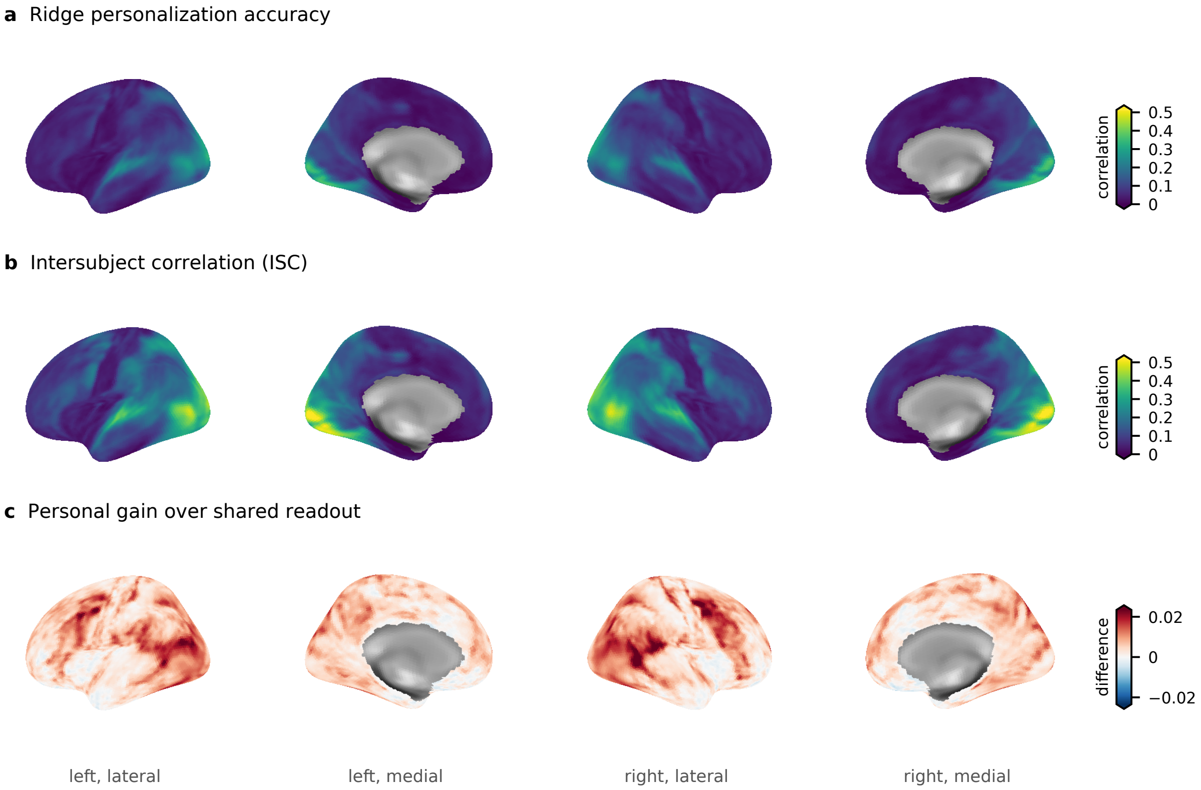


Supplementary Fig. 4: **Cortical maps in Spacetop (four views).** Group means over the 79 participants at each of the 18,954 cortical vertices, plotted on the cohort-matched display scales of Fig. 4 of the main text: (a) held-out accuracy of ridge personalization, (b) the intersubject correlation, (c) the gain over the shared readout.

### Supplementary Note 9 Per-participant fine-tuning study

*Design.* A separate prespecified study, in 30 other participants from distinct family units that excluded its two development participants and their families, compared adaptation methods at four amounts of labeled calibration data: 91, 356, 710 and 1,418 seconds. Each amount took the first rows of each of the seven calibration clips and included the two validation clips, the second clip of each calibration run, and no method was refitted after selection. The amounts are labeled seconds from runs that were acquired and preprocessed in full, not shorter scans. Accuracy was scored as in the main text, with participant-bootstrap intervals and sign-flip tests over 10,000 draws. Two families of four primary contrasts, one per amount, were corrected together by the Holm method.

The first family compared fine-tuning with frozen readouts that use only the participant's data. Every parameter of the released model with a rank-128 readout, 138,306,713 in all, was fine-tuned on the participant's calibration data. Learning rates from $10^{-5}$ to $10^{-2}$ in powers of ten, each with and without an L2 penalty of 100 toward the pretrained weights, were searched for up to 400 steps, with validation every 10 steps, early stopping after 10 validations without improvement and the untrained state kept as a candidate; the selected configuration was trained with three seeds. Early stopping kept the untrained state for 0 to 4 participants per amount, and the largest learning rate was selected for 4 to 16. The frozen comparator was the better, on validation data, of a trained readout on the frozen backbone and a ridge readout of the frozen representation warm-started at the zero-shot prediction. The second family added a personal ridge correction to a shared readout built as in the main text. Its penalty, from $10^0$ to $10^{10}$, was chosen on the two validation clips with the shared readout itself as a candidate, ties going to the shared readout, and the correction was not refitted.

*Results.* Per-participant fine-tuning stayed below the zero-shot prediction at every amount, and neither per-participant method improved on it (Supplementary Table 14). Fine-tuning was less accurate than the frozen comparator at 356, 710 and 1,418 labeled seconds after Holm correction, and the difference was not resolved at 91 seconds. The frozen comparator was below the zero-shot prediction at 91 and 356 seconds; at 710 and 1,418 seconds the difference was not resolved, and at 1,418 seconds it was 0.0005 ($-0.0061$ to 0.0065). The shared readout, which uses no data from the participant, exceeded the zero-shot prediction by 0.0104 (0.0075 to 0.0130; 27 of 30 participants), and its mean accuracy was above that of every per-participant method at every amount. Adding the personal correction lowered mean accuracy below the shared readout at every amount, by 0.0286 at 91 seconds and by 0.0047 at 1,418 seconds; after Holm correction the difference was declared at 91 and 356 seconds and not resolved at 710 and 1,418 seconds. The correction of the main text differs in choosing its penalty by leaving one calibration run out and in refitting on both runs (Methods). The per-participant methods used no other participant's data, so this study answers a narrower question than the joint fine-tuning comparison of the main text, and its fine-tuning differs from LP-FT (Supplementary Note 6), which was run in the participants of the main text, started from the shared readout with the correction and used encoder learning rates of at most $10^{-5}$. The study tested one search in one cohort, and we draw no conclusion from it about fine-tuning in general.

Supplementary Table 14: **Per-participant fine-tuning study.** Held-out accuracy of each method and of its reference, their paired difference with a 95% participant-bootstrap interval, the sign-flip $p$ (Holm-adjusted over the eight primary contrasts in the first two panels, unadjusted in the last two), and the number of the 30 participants with a positive difference. The frozen comparator is the better, on validation data, of a trained readout on the frozen backbone and a warm-started ridge readout. The ridge correction's penalty was chosen on two validation clips, without refitting. Labeled rows are seconds of retained movie; the shared readout uses none of the participant's data.

| Labeled rows | Method | Reference | Difference (95% CI) | $p$ | Above zero |
| ---: | --- | --- | --- | --- | --- |
| *Fine-tuning minus frozen comparator (primary, Holm-adjusted)* | | | | | |
| 91 | 0.0596 | 0.0664 | −0.0068 (−0.0188 to 0.0050) | 0.3656 | 13 of 30 |
| 356 | 0.0715 | 0.0854 | −0.0139 (−0.0227 to −0.0058) | 0.0060 | 6 of 30 |
| 710 | 0.0785 | 0.0897 | −0.0113 (−0.0174 to −0.0057) | 0.0018 | 7 of 30 |
| 1,418 | 0.0751 | 0.0933 | −0.0182 (−0.0233 to −0.0135) | 0.0008 | 2 of 30 |
| *Shared readout with ridge correction minus shared readout (primary, Holm-adjusted)* | | | | | |
| 91 | 0.0746 | 0.1032 | −0.0286 (−0.0404 to −0.0176) | 0.0008 | 4 of 30 |
| 356 | 0.0946 | 0.1032 | −0.0086 (−0.0159 to −0.0030) | 0.0025 | 6 of 30 |
| 710 | 0.0974 | 0.1032 | −0.0058 (−0.0112 to −0.0013) | 0.0765 | 10 of 30 |
| 1,418 | 0.0985 | 0.1032 | −0.0047 (−0.0116 to 0.0007) | 0.3656 | 15 of 30 |
| *Frozen comparator minus zero-shot (secondary, unadjusted)* | | | | | |
| 91 | 0.0664 | 0.0928 | −0.0264 (−0.0355 to −0.0176) | 0.0001 | 6 of 30 |
| 356 | 0.0854 | 0.0928 | −0.0074 (−0.0128 to −0.0026) | 0.0061 | 11 of 30 |
| 710 | 0.0897 | 0.0928 | −0.0031 (−0.0078 to 0.0015) | 0.2053 | 16 of 30 |
| 1,418 | 0.0933 | 0.0928 | +0.0005 (−0.0061 to 0.0065) | 0.8843 | 19 of 30 |
| *Shared readout minus zero-shot (secondary, unadjusted)* | | | | | |
| none | 0.1032 | 0.0928 | +0.0104 (0.0075 to 0.0130) | 0.0001 | 27 of 30 |

### Supplementary Note 10 Fitted parameters and measured compute

Supplementary Table 15: **Fitted parameters and measured compute.** Times are reported as recorded, on different hardware and for different fitting stages: wall-clock time for the ridge and alignment methods, GPU time from per-job allocation ledgers for joint fine-tuning, and GPU time from timers inside the jobs for LP-FT and the fine-tuning confirmation, which excludes job start-up and data staging. Not recorded: feature extraction, which all methods share, zero-shot inference and the input-feature baseline.

| Method | Fitted parameters | Fitted for | Hardware | Measured time |
| --- | --- | --- | --- | --- |
| Zero-shot | none | – | – | not recorded |
| Shared readout | $2{,}048 \times 18{,}954$ weights and 18,954 intercepts (38,836,746) | each fold, shared by its participants | CPU, one process, at most eight threads | four shared readouts and 30 corrections with their test predictions: 247 s in all |
| Personal ridge correction | $2{,}048 \times 18{,}954$ weights and 18,954 intercepts (38,836,746) | each participant | as above | included above (full-cohort learning curves: 2,130 s HCP, 2,949 s Spacetop) |
| Spatial personalization | one orthogonal transform per 20-mm-radius searchlight, summed into a sparse vertex mapping; number of entries not recorded | each participant | CPU, eight one-thread workers (14 workers for full-cohort maps) | 30 HCP maps in 1,811 s (456 s median); 253 full-cohort maps (174 HCP + 79 Spacetop) in 16,204 s (892 s HCP / 912 s Spacetop median) |
| Joint fine-tuning | 133,021,841 shared parameters and 2,642,436 per readout block ($128 \times 20{,}484$ weights and 20,484 biases); 510,890,189 in the largest models, with 143 blocks | each evaluation participant and seed (90 models) | NVIDIA H200 GPU | 24 GPU-s per model (median; at most 29), 73 per participant for three seeds; peak memory 10.7 GB; 0.83 GPU-hours in all, with a probe job, data staging and one preempted job |
| Individual FIR model | $55{,}040 \times 18{,}954$ weights and 18,954 intercepts (1,043,247,114), with one penalty per vertex | each participant and amount | CPU, one process, at most eight threads | FIR and single-delay models at four amounts for 30 participants, with their test predictions: 719 s; 22 s per participant (median) |
| Ridge personalization + LP-FT | 135,233,681 encoder parameters and a readout of $2{,}048 \times 18{,}954$ weights and 18,954 intercepts (38,836,746) | each participant and amount, three seeds | NVIDIA H200 GPU | 120 participant-amount pairs: 2,209 GPU-s, 74 per participant, of which 794 for selection, 294 for refits, 790 for building and checking readouts and 329 for checks at step 0 |
| Ridge personalization + LoRA | rank-8 adapters on the query, key, value and output projections of the eight attention layers, and a readout of $2{,}048 \times 18{,}954$ weights and 18,954 intercepts; adapter count not recorded | each Spacetop participant and amount, three seeds | NVIDIA H200 GPU | Spacetop phase, 158 participant-amount cells: 14,783 GPU-s; the HCP development phase is not included |

### Supplementary Note 11 Spacetop protocol amendments

The protocol was amended five times, each time before any test-session target existed and with what had been seen recorded: the outcome “positive but below threshold” was added after the dry run; a check of the clip manifest was restricted to the fields that the pipeline reads; the zero-shot readout was indexed as the released checkpoint stores it, as a single unseen-subject row; a stop for runs with many constant vertices was raised from 1% to 2% of the valid vertices; and a free-disk gate before the test-session build was lowered from 80 to 60 GiB. None changed the primary contrast, the thresholds, the cohort, the split, the methods or the separation of calibration and test data.
